# A CHIP·CHMP2B E3 ligase complex ubiquitinates CHMP4B and regulates endo-lysosomal morphology

**DOI:** 10.64898/2026.12.02.770527

**Authors:** Ryan Rodriguez, Jo-Yann Tremolet de Villers, Graham Wallace, Ran Ming, Holly Haver, Jamie Scaglione, Erik J. Soderblom, K. Matthew Scaglione

## Abstract

CHIP is a key E3 ligase that counters aging and neurodegeneration. Canonically, CHIP functions by binding the C-terminal aspartate of chaperones and ubiquitinating chaperone-bound misfolded proteins targeting them for degradation. Other proteins also bind the CHIP TPR domain, but their roles are unclear. Using a proximity-labeling screen, we find that CHIP binds additional C-terminal aspartate residue (CAspR) proteins and show that one, CHMP2B, functions as a substrate adaptor. CHMP2B binds the CHIP TPR domain, and the CHIP·CHMP2B complex ubiquitinates CHMP4B. Mutations in CHMP2B that cause FTD/ALS and mutations in CHIP that cause SCA48 disrupt the CHIP·CHMP2B complex and impair CHMP4B ubiquitination, correlating with the accumulation of aberrant endo-lysosomes. Restoring the targeting of FTD/ALS-mutant CHMP2B to CHIP restores CHMP4B ubiquitination and ameliorates these endo-lysosomal defects. Together, our studies identify CHIP as the catalytic component of a multi-subunit E3 ligase that uses the CAspR protein CHMP2B as a substrate adaptor to ubiquitinate CHMP4B and regulate endo-lysosomal morphology, and may provide insight into how CHIP and CHMP2B mutations contribute to SCA48 and FTD/ALS.

## Introduction

To maintain proteostasis, cells employ multiple pathways that recognize and handle misfolded proteins. Among pathways that handle misfolded proteins are molecular chaperones that assist in protein refolding and the ubiquitin proteasome system that targets proteins for degradation. One protein, C-terminus of Hsc70 Interacting Protein (CHIP) bridges these pathways and ubiquitinates chaperone-bound misfolded proteins targeting them for degradation ^1, 2^. By clearing misfolded proteins CHIP prevents their accumulation and provides protective effects in a wide range of neurodegenerative diseases that are characterized by the accumulation of misfolded proteins^3–5^. In addition to being generally neuroprotective, mutations in CHIP also cause neurodegeneration with recessive mutations causing spinocerebellar ataxia autosomal recessive type 16 (SCAR16), whereas dominant mutations cause SCA48^6,7^.

Mechanistically, CHIP targets misfolded proteins by recruiting chaperones via an N-terminal tetratricopeptide repeat (TPR) domain and E2 ubiquitin-conjugating enzymes through a C-terminal U-box. The TPR domain binds the C-terminal -I/MEEVD of Hsp70 and Hsp90 by forming a carboxylate clamp with the terminal aspartate^8^. Positional-scanning studies further defined this motif beyond the P1 aspartate with valine or proline at P2 and bulky or hydrophobic residues at P3, P4, and P5 as being optimal binders to the CHIP TPR domain^9^.

In addition to binding the C-termini of chaperones the CHIP TPR domain can also engage additional proteins. Caspase cleavage of tau generates a C-terminus ending in aspartate that binds the CHIP TPR domain^9^, and the membrane-anchored protein CHIC2 binds the same domain through a C-terminal −IFRPD motif^10, 11^. These findings suggest that proteins terminating in a free C-terminal aspartate, here termed <u>C</u>-terminal <u>Asp</u>artate <u>R</u>esidue (CAspR) proteins, engage the CHIP TPR domain through the terminal aspartate. One unanswered question is: how widespread are such CAspR interactions, and do they redirect CHIP toward new substrates?

Here, using proximity labeling, we identify Charged Multivesicular Body Protein 2B (CHMP2B) as a CAspR protein that binds the TPR domain of CHIP through its C-terminal -ALGVD motif and an upstream acidic region. CHMP2B acts as a substrate adaptor for CHIP, directing K63-linked ubiquitination of the ESCRT-III subunit CHMP4B. SCA48-causing mutations in the CHIP TPR domain and FTD/ALS-causing mutations in the CHMP2B C-terminus weaken the CHIP–CHMP2B interaction, impairing CHMP4B ubiquitination and correlating with the accumulation of aberrant endo-lysosomes. Strikingly, appending the five C-terminal residues of CHMP2B to the FTD-associated truncated mutant is sufficient to restore CHMP4B ubiquitination and rescue the endo-lysosomal defects. Together, these findings establish CHIP as the catalytic core of a multi-subunit E3 ligase that uses the CAspR protein CHMP2B as a substrate adaptor, and suggest a shared mechanism by which mutations in CHIP and CHMP2B disrupt ESCRT-III function in SCA48 and FTD/ALS.

## Results

### A proximity labeling screen identifies CAspRs in proximity to the TPR domain of CHIP

Mutations in the TPR domain of CHIP that cause SCA48 concentrate to regions that stabilize the TPR fold with some mutated residues being important for forming the carboxy clamp with the C-termini of chaperones (Figure 1a). This, coupled with recent findings that proteins other than chaperones can bind to the TPR domain of CHIP led us to hypothesize that these mutations may disrupt the interaction of CHIP with key regulatory proteins. To test this hypothesis, we performed a proximity labeling screen using miniTurbo (MT) as a negative control and compared proteins labeled with CHIP^MT^ and a SCA48 TPR mutant that is defective in binding chaperone, CHIP^A52G,MT^ (Figure 1b)^12^. As expected, we found that CHIP^MT^ samples were enriched for chaperones compared to negative control and that CHIP^A52G,MT^ had decreased labeling of chaperones as compared to CHIP^MT^ (Figure 1c,d; Figure EV 1a-d). To identify proteins that potentially bind to CHIP via its TPR domain we compared the proteins labeled by CHIP^A52G,MT^ to CHIP^MT^ and found that the TPR mutation resulted in a decrease in proteins that terminate in aspartic acid (Figure 1e,f). We also found an enrichment for proteins terminating in phenylalanine, however we were unable to measure significant affinity for these C-termini with CHIP (Figure EV 1e). To determine which CAspR proteins were likely to bind CHIP we also utilized CHIPScore to calculate the expected binding affinity between CAspR proteins and the CHIP TPR domain (Figure 1g) and also generated a LOGO plot to demonstrate that the most common C-terminal residues were similar to the I/MEEVD present in Hsp70/90 (Figure 1h)^9, 13^. Because the TPR domain of CHIP forms a carboxy clamp with the terminal aspartic acid of chaperones, we hypothesized that CAspR proteins may bind to the TPR domain of CHIP and be functionally relevant.

**Figure 1:**
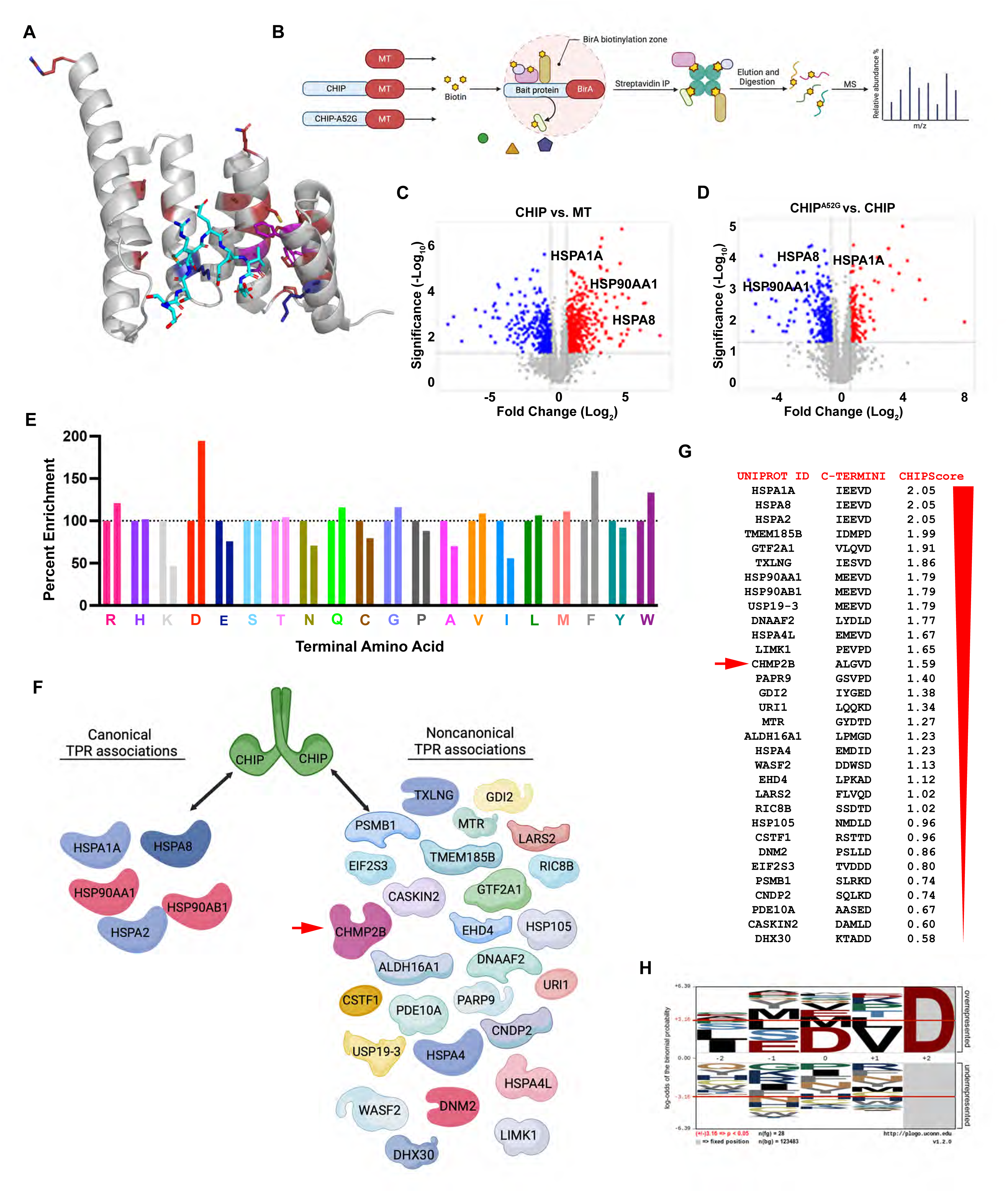
**A proximity labeling screen identifies an enrichment of CAspR proteins near CHIP in a TPR-dependent manner. A.** SCA48 mutations cluster between the first and second TPR repeats in CHIP. A ribbon model of the TPR domain of CHIP bound to the C-termini of Hsp90 (PDB:2C2L). SCA48 mutations are colored red (G33, A45, A46, A49, A52, I53, P57, L58, R66, A67, C69, Q74, A79, A86, G101, A113), residues that form the carboxy clamp with the C-terminal aspartate are shown in blue (K30, K95), and residues that both form the carboxy clamp and are mutated in SCA48 are shown in purple (N34, N65). **B.** Schematic of the proximity labeling experiment **C,D.** Quantitative proteomics reveals proteins that are in proximity to CHIP in a TPR-dependent manner. HEK293T cells were transfected with either miniTurbo (MT), ^MT^CHIP, or the SCA48 TPR mutant ^MT^CHIP^A52G^ for 47 hours prior to addition of biotin. After one-hour cells were washed and streptavidin pulldowns were performed. Eluates were analyzed by quantitative mass spectrometry (n=3). The assay was validated by the enrichment of chaperones with ^MT^CHIP compared to MT **(C)** and the decrease in chaperones in ^MT^CHIP^A52G^ compared to ^MT^CHIP **(D)**. **E.** Quantification of the enrichment of C-terminal residues identified in **D**. The percent enrichment is shown as compared to the expected prevalence of all C-terminal residues in the human proteome. The expected prevalence was calculated using the UniProt human proteome. **F.** CAspR proteins are enriched in proximity to CHIP in a TPR dependent manner. A schematic of proteins that terminate in aspartic acid and identified as in enriched in **E** are shown. **G.** The CHIPScore for each C-terminal 5mer from **F** was calculated. **H**. pLogo of the C-terminal sequences of proteins enriched in proximity to the CHIP TPR domain, aligned at the terminal residue, showing significant over-representation of a C-terminal aspartate and the flanking CAspR motif. Residue height reflects the log-odds of the binomial probability relative to the background proteome, and the red line marks the P < 0.05 significance threshold.

### CHMP2B binds to the TPR domain of CHIP in part through its C-terminal -ALGVD motif

Patients with SCA48 have cognitive deficits in addition to ataxia and have been misdiagnosed with FTD^14^. Of note, CHMP2B, a protein that causes FTD/ALS when mutated^15^, was identified as a CAspR whose proximity to CHIP was decreased by a CHIP TPR mutation that causes SCA48 (CHIP^A52G^) (Figure 1e; Figure EV 2a). This led us to hypothesize that the TPR domain of CHIP binds the C-terminus of CHMP2B in a manner similar to its binding of chaperones (Figure 2a). To test whether the CHIP–CHMP2B interaction occurs in cells and whether it requires the C-terminal -VD of CHMP2B, we performed NanoBiT complementation assays. Co-expression of LgBiT-CHIP and SmBiT-CHMP2B generated significant luciferase signal relative to the negative control, and this signal was reduced when the C-terminal -VD of CHMP2B was deleted (CHMP2B^ΔVD^) (Figure 2b; Figure EV 2b,c).

**Figure 2:**
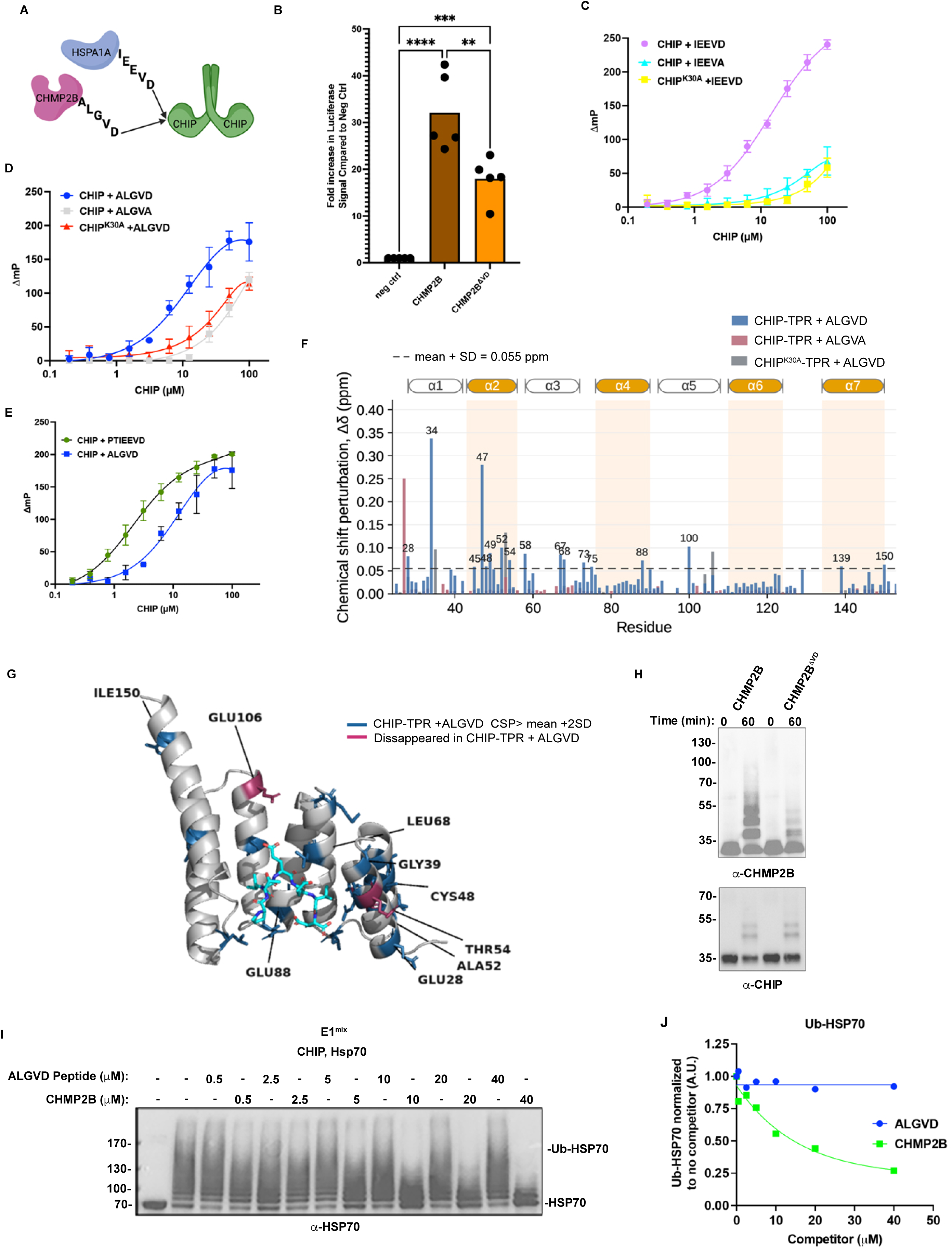
**The C-terminal -ALGVD binds to the TPR domain of CHIP but does not fully recapitulate the CHIP/CHMP2B interaction. A.** An illustration of the potential competition between CHMP2B and HSP70 for binding to the TPR domain of CHIP. **B.** CHIP and CHMP2B interact in cells in a manner partially dependent on the terminal -VD of CHMP2B. NanoBiT luciferase complementation assays were performed in HEK293T cells. Cells were transfected and collected for analysis after 24 hours. The data was normalized to the negative control (n=3; p-value: ** = <0.01, *** = <0.001, **** = <0.0001). **C-E.** The C-terminal residues of CHMP2B bind to CHIP *in vitro* in a manner dependent on the terminal aspartate of the peptide and the presence of carboxy clamp residue K30 of CHIP. Fluorescence polarization assays were performed with the indicated rhodamine labeled peptides that mimic the C-termini of either Hsp70 (positive control) or CHMP2B with or without the C-terminal aspartate mutated to alanine with CHIP or CHIP^K30A^ (n=3). **F.** The C-termini of CHMP2B binds to the TPR domain of CHIP. ^15^N-labelled CHIP TPR domain or CHIP^K30A^ TPR domain was purified and analyzed by 2D ^1^H-^15^N HSQC analyzed either alone or in the presence of a 1:1 ratio of either -ALGVD or -ALGVA peptide. Chemical shift perturbations were measured and are reported. **G.** Structural model of residues that had significant CSPs or disappeared in **F**. **H.** The C-terminal -VD residues of CHMP2B are necessary for efficient ubiquitination by CHIP. *In vitro* ubiquitination assays were performed using either CHMP2B or a CHMP2B mutant that lacks the terminal -VD (CHMP2B^ΔVD^). Ubiquitination assays were performed for one hour at 37°C prior to analysis by SDS-PAGE and western blotting (n=3). **I.** Full length CHMP2B, but not the -ALGVD peptide, can outcompete HSP70 for binding to and ubiquitination by CHIP. *In vitro* ubiquitination assays were performed for one hour at 37°C prior to analysis by SDS-PAGE and western blotting (n=3). **J.** Quantification of I.

We next sought to biochemically characterize the interaction between CHIP and CHMP2B. Using an *in vitro* fluorescence polarization (FP) assay, we compared CHIP binding to the C-terminus of its canonical partner Hsp70 (r-IEEVD) with that of CHMP2B (r-ALGVD) and tested the dependence of each interaction on the C-terminal aspartate (r-IEEVA, r-ALGVA) and on an intact carboxylate clamp (CHIP^K30A^, a TPR mutation that disrupts clamp formation). As five-residue motifs, the two C-termini bound CHIP with comparable affinity (Kd = 13.7 µM [95% CI, 9.7-19.7 μM] for r-IEEVD and 15.3 µM [95% CI, 7.9-33.0 μM] for r-ALGVD), and binding of both was strongly reduced by either the CHIP^K30A^ mutation or substitution of the C-terminal aspartate (Figure 2c-e). Thus -ALGVD engages the CHIP TPR domain through its terminal aspartate similar to the canonical -IEEVD.

To ask whether this recognition extends to other predicted CAspR proteins, we tested three additional C-terminal peptides by FP. A peptide corresponding to the Taspase1 cleaved C-terminus of the TFIIAα subunit (r-PLVLQVD), which has a high CHIPScore, bound the CHIP TPR domain robustly (K_d_ of 9.2 µM [95% CI, 5.9-14.3 μM]), and this binding was abolished by mutation of its C-terminal aspartate or by the CHIP^K30A^ mutation (Figure EV 2e) in contrast, two peptides with low CHIPScores showed no appreciable binding above negative controls (Figure EV 2f,g). A free C-terminal aspartate is therefore necessary but not sufficient for engagement, and CHIPScore predicts productive CAspR interactions.

We previously found that a seven-residue Hsp70 peptide (r-PTIEEVD) bound CHIP approximately sevenfold more tightly than the -IEEVD pentapeptide, indicating that residues upstream of -IEEVD contribute to binding. To test whether CHMP2B is similarly tuned by its upstream residues, we compared seven-residue peptides for both proteins. Extending the Hsp70 peptide again increased affinity (K_d_ = 1.5 µM [95% CI, 1.1-2.1 μM]), whereas extending the CHMP2B peptide did not with the CHMP2B seven-mer bound more weakly than the -ALGVD five-mer (Figure EV 2h), identifying -ALGVD as the optimal CHMP2B recognition unit. Thus, the optimal CHIP-binding peptide is the seven-residue -PTIEEVD for Hsp70 and the five-residue -ALGVD for CHMP2B, and when each protein is represented by its optimal peptide, CHIP binds Hsp70 with approximately sevenfold higher affinity than CHMP2B.

To confirm that the C-terminus of CHMP2B binds directly to the TPR domain of CHIP, we performed ¹H–¹⁵N HSQC NMR on the ¹⁵N-labelled CHIP TPR domain in the presence of the -ALGVD peptide, the aspartate-mutant -ALGVA peptide, or the -ALGVD peptide together with the carboxylate-clamp mutant CHIP^K30A^. The -ALGVD peptide induced chemical shift perturbations in the CHIP TPR spectrum. These perturbations required the C-terminal aspartate and were abolished by the CHIP^K30A^ mutation (Figure 2f–g; Figure EV 2i), consistent with a direct interaction through the carboxylate clamp.

We next sought to confirm that CHMP2B engages catalytically active CHIP. To test this, we performed *in vitro* ubiquitination assays with CHMP2B and CHMP2B^ΔVD^. CHMP2B was ubiquitinated by CHIP *in vitro*, consistent with its binding to a functional ligase. Ubiquitination of CHMP2B^ΔVD^ was reduced relative to wild-type CHMP2B but was not completely eliminated (Figure 2h), indicating that determinants outside the C-terminus also contribute to the CHIP–CHMP2B interaction.

Because ubiquitination of CHMP2B^ΔVD^ was not eliminated, we next asked whether the -ALGVD C-terminus alone is sufficient to account for CHMP2B binding to CHIP. We performed *in vitro* ubiquitination assays using Hsp70 as the substrate and increasing amounts of either the CHMP2B C-terminal -ALGVD peptide or full-length CHMP2B as competitors. Full-length CHMP2B outcompeted Hsp70 and prevented its ubiquitination, whereas the -ALGVD peptide did not (Figure 2i,j). Together, these data are consistent with the C-terminal -ALGVD sequence of CHMP2B interacting with CHIP in a manner that is necessary but not sufficient to explain the full CHIP–CHMP2B interaction.

### CHMP2B contains a negatively charged region that binds the TPR domain of CHIP

The inability of the CHMP2B C-terminal -ALGVD peptide to outcompete Hsp70 and block its ubiquitination as effectively as full-length CHMP2B (Figure 2i,j) suggested that additional contacts between CHIP and CHMP2B increase CHMP2B’s affinity for CHIP. Beyond client C-termini, the CHIP TPR domain also binds tau, and phosphorylation of tau increases this affinity^16^. Similarly, a negatively charged WED domain in BNIP-H (BCL2/adenovirus E1B 19-kDa protein-interacting protein homolog) binds the CHIP TPR domain^17^. We therefore hypothesized that a negatively charged region of CHMP2B might likewise engage the TPR domain. Analyzing the CHMP2B sequence, we identified a highly negatively charged region ∼60-80 residues from the C-terminus (CHMP2B^131–160^; Figure 3a). To test whether it binds CHIP, we generated a rhodamine-labelled peptide mimicking this region (CHMP2B^131–160^) and measured binding by fluorescence polarization. The charged-region peptide bound CHIP, albeit with lower affinity than the CHMP2B C-terminus (Figure 3b; Kd of ≥44.7 µM [approximate value, did not reach saturation]). To confirm that it binds the TPR domain directly, we performed ¹H–¹⁵N HSQC NMR on the ¹⁵N-labelled CHIP TPR domain and found that the CHMP2B^131-160^ peptide induced chemical shift perturbations in the TPR spectrum, consistent with a direct interaction (Figure 3c,d; Figure EV 3a). Together these data identify a second CHIP-binding site within CHMP2B.

**Figure 3:**
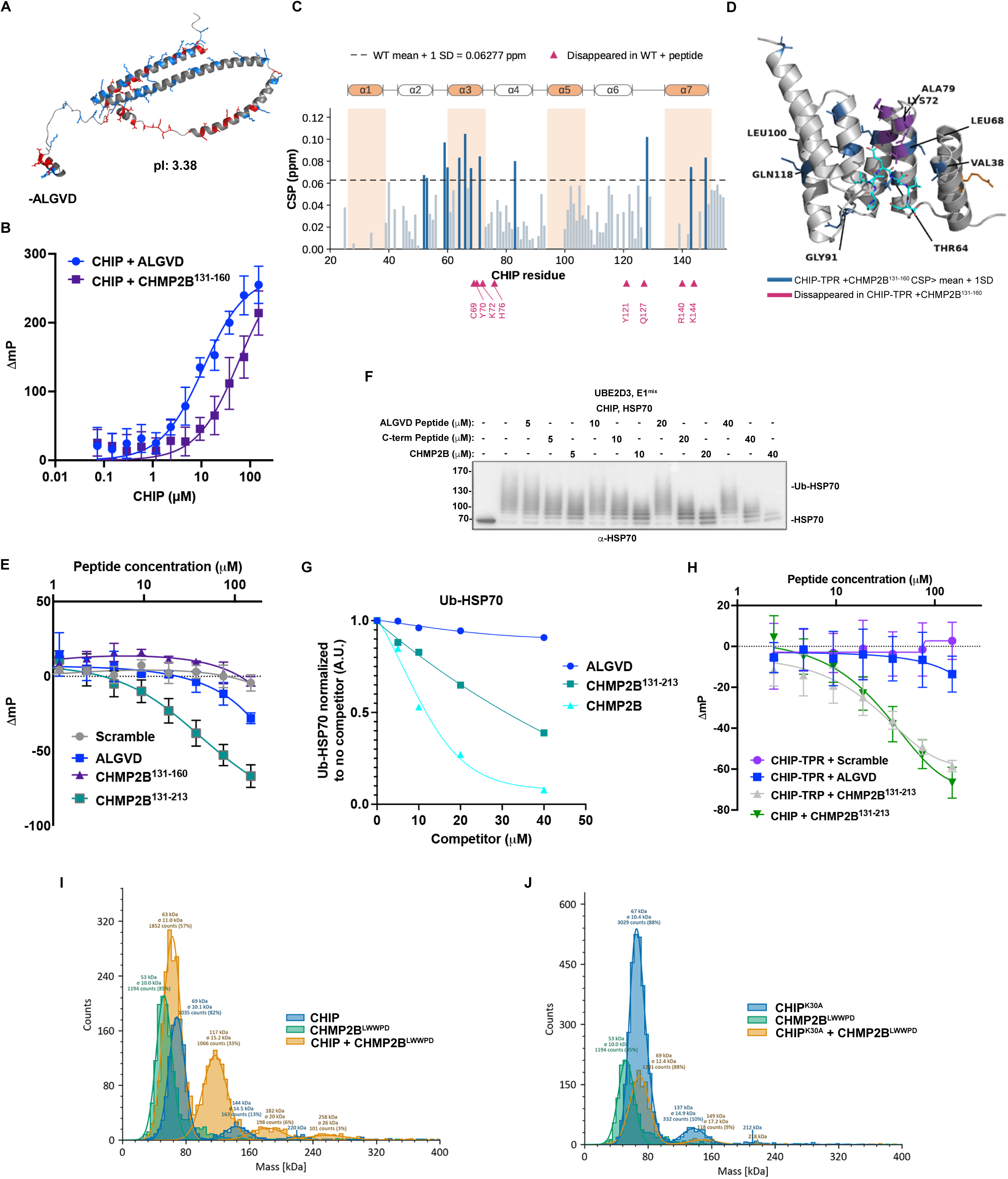
**CHMP2B contains a second charged domain that binds to the TPR domain of CHIP. A.** A structural model of CHMP2B was generated by AlphaFold and the -ALGVD and negatively charged region are highlighted. **B.** The negatively charged domain of CHMP2B binds to CHIP. Fluorescence polarization was performed to compare binding of the C-termini of CHMP2B (-ALGVD), and the highly charged region of CHMP2B spanning from residues 131-160 (CHMP2B^131-160^) (n=3). **C.** The charged domain of CHMP2B directly binds to the TPR domain of CHIP. ^15^N-labelled CHIP TPR domain was purified and analyzed by 2D ^1^H-^15^N HSQC analyzed either alone or a 4:1 ratio of CHMP2B^131-160^ peptide to CHIP. **D.** Structural model of residues that had significant CSPs or disappeared in **C**. **E.** A peptide containing both the charged region of CHMP2B and the -ALGVD C-termini effectively displaces a peptide that mimics the C-termini of Hsp70. CHIP was preincubated with a rhodamine labelled peptide that mimics the C-termini of HSP70 (r-PTIEEVD) and then addition of unlabeled peptide was added that was either a scrambled peptide (-DGVLA), the C-termini of CHMP2B (-ALGVD), the charged domain of CHMP2B (CHMP2B^131-160^), or the final 83 residues 131-213 of CHMP2B (CHMP2B^131-213^) (n=3). **F.** The C-terminal 83 amino acids of CHMP2B effectively outcompetes HSP70 for binding of CHIP. *In vitro* ubiquitination assays were performed with increasing concentration of either a peptide mimicking the C-termini of CHMP2B (-ALGVD), the final 83 residues of CHMP2B (CHMP2B^131-213^), or full-length CHMP2B. Ubiquitination assays were performed for one hour at 37°C prior to analysis by SDS-PAGE and western blotting (n=3). **G.** Quantification of **F**. **H.** Additional interactions between the C-termini of CHMP2B occur on a single CHIP TPR domain. FP competition assays were performed with preloaded r-PTIEEVD Hsp70 peptide with either scramble, -ALGVD, or CHMP2B^131-213^ and the isolated CHIP TPR domain. Results were compared with the CHMP2B^131-213^ peptide with the CHIP dimer **(E)**. The CHMP2B^131-213^ peptide competed equivalent amounts of r-PTALVD Hsp70 peptide with either CHIP or CHIP-TPR domain (n=3). **I,J.** Mass photometry demonstrates that CHMP2B binds to the CHIP dimer. Mass photometry experiments were performed with either CHIP **(I)** or CHIP^K30A^ **(J)** and CHMP2B^LWWPD^ revealing that CHMP2B engages a CHIP dimer and can bind with either a ratio of 2:1 or 2:2 CHIP: to CHMP2B.

Although the charged region bound CHIP more weakly than the -ALGVD or -PTIEEVD C-terminal peptides, we reasoned that it could provide an additional, avidity-enhancing contact. To test this, we generated a C-terminal fragment spanning the last 83 residues of CHMP2B (CHMP2B^131-213^), which contains both the charged region and the -ALGVD motif, and compared its ability to outcompete Hsp70 for CHIP by FP. We prebound CHIP with the rhodamine-labelled Hsp70 C-terminus (r-PTIEEVD) and titrated in increasing amounts of the -ALGVD peptide, the charged-region peptide (CHMP2B^131-160^), or the 83-residue fragment (CHMP2B^131-213^). The CHMP2B^131-160^ peptide did not appreciably reduce the CHIP–r-PTIEEVD interaction and the -ALGVD peptide reduced it only modestly, whereas the CHMP2B^131-213^ fragment, containing both determinants, effectively outcompeted r-PTIEEVD (Figure 3e). We confirmed this by *in vitro* ubiquitination assays of Hsp70, finding that the 83-residue fragment inhibited Hsp70 ubiquitination by CHIP far more efficiently than the -ALGVD peptide (Figure 3f,g).

Because CHIP is a dimer, we next asked whether one or both TPR domains are required to engage CHMP2B^131-213^. Using the isolated CHIP TPR domain, which is monomeric, we found that CHMP2B^131-213^ competed off r-PTIEEVD as efficiently as it did with full-length dimeric CHIP, indicating that a single TPR domain is sufficient to bind CHMP2B^131-213^ consistent with both CHMP2B sites engaging a single CHIP TPR domain (Figure 3h). CHIP has also recently been reported to exist as both a monomer and a dimer^18^, raising the possibility of a 1:1 CHIP–CHMP2B complex. To define the stoichiometry, we turned to mass photometry. Because the CHIP–CHMP2B K_d_ is higher than the low-nanomolar concentrations used in mass photometry, we used a CHMP2B variant with an optimized, higher-affinity C-terminus (mCherry-CHMP2B^LWWPD^) to stabilize the complex^9^. Alone, CHIP was observed almost exclusively as a ∼67 kDa species (a CHIP dimer) and mCherry-CHMP2B^LWWPD^ as a ∼53 kDa monomer. Mixing the two produced a new ∼117 kDa species, consistent with a CHIP dimer bound to one CHMP2B (2:1). In addition we also observed an additional ∼168 kDa species, consistent with a dimer bound to two CHMP2B molecules (2:2) (Figure 3i). Complex formation required the carboxylate clamp, as CHIP^K30A^ formed neither species (Figure 3j). Thus, CHIP engages CHMP2B^LWWPD^ as a dimer in which each TPR domain independently binds one CHMP2B through the carboxylate clamp.

Because mass photometry detects only species above ∼40 kDa, we confirmed the oligomeric state of recombinant CHIP by an orthogonal, solution-based method, size-exclusion chromatography coupled to multi-angle light scattering (SEC-MALS). CHIP eluted predominantly as a ∼80 kDa species corresponding to a dimer, with minor higher-order oligomers (∼170–220 kDa) consistent with prior reports (Figure EV 3b)^12, 19^. Although CHIP can undergo regulated monomerization under certain conditions^18^, our mass photometry and SEC-MALS data indicate that, under our conditions, CHMP2B binds the CHIP dimer. Together these data are consistent with additional interactions outside of the C-terminal -ALGVD motif in driving the CHIP-CHMP2B interaction.

### Identification of CHMP2B as a substrate adaptor for CHIP

The recruitment of CHMP2B to CHIP initially led us to hypothesize that CHMP2B was itself a CHIP substrate. However, deletion of CHIP produced no detectable change in CHMP2B levels in cells (Figure EV 4a-d), arguing against this possibility. Because Hsp70 acts as a substrate adaptor that delivers chaperone-bound clients to CHIP for ubiquitination, we next considered whether CHMP2B might function analogously. In cells expressing FTD/ALS-mutant CHMP2B, CHMP4B accumulates on aberrant endo-lysosomal structures^20^, leading us to hypothesize that the CHIP·CHMP2B complex might ubiquitinate CHMP4B. To test this, we transfected cells with CHMP4B alone or together with CHMP2B and either wild-type CHIP, a TPR-binding-deficient SCA48 variant CHIP, or catalytically inactive CHIP. Consistent with our hypothesis, we observed a laddering pattern on CHMP4B indicative of ubiquitination that required both CHMP2B and CHIP and was abolished by the SCA48 TPR mutant or catalytically inactive CHIP (Figure 4a). To confirm that this banding reflected ubiquitin, we pulled down CHMP2B from cells expressing CHMP2B, CHMP4B, and CHIP and treated the samples with ubiquitin-specific protease 21 (USP21), a promiscuous deubiquitinase that cleaves all ubiquitin-chain linkages^21^. USP21 removed the laddering above CHMP4B in a dose-dependent manner, and preincubation of USP21 with inhibitors prevented this loss, confirming that the bands correspond to ubiquitinated CHMP4B generated by the CHIP·CHMP2B complex (Figure 4b).

**Figure 4:**
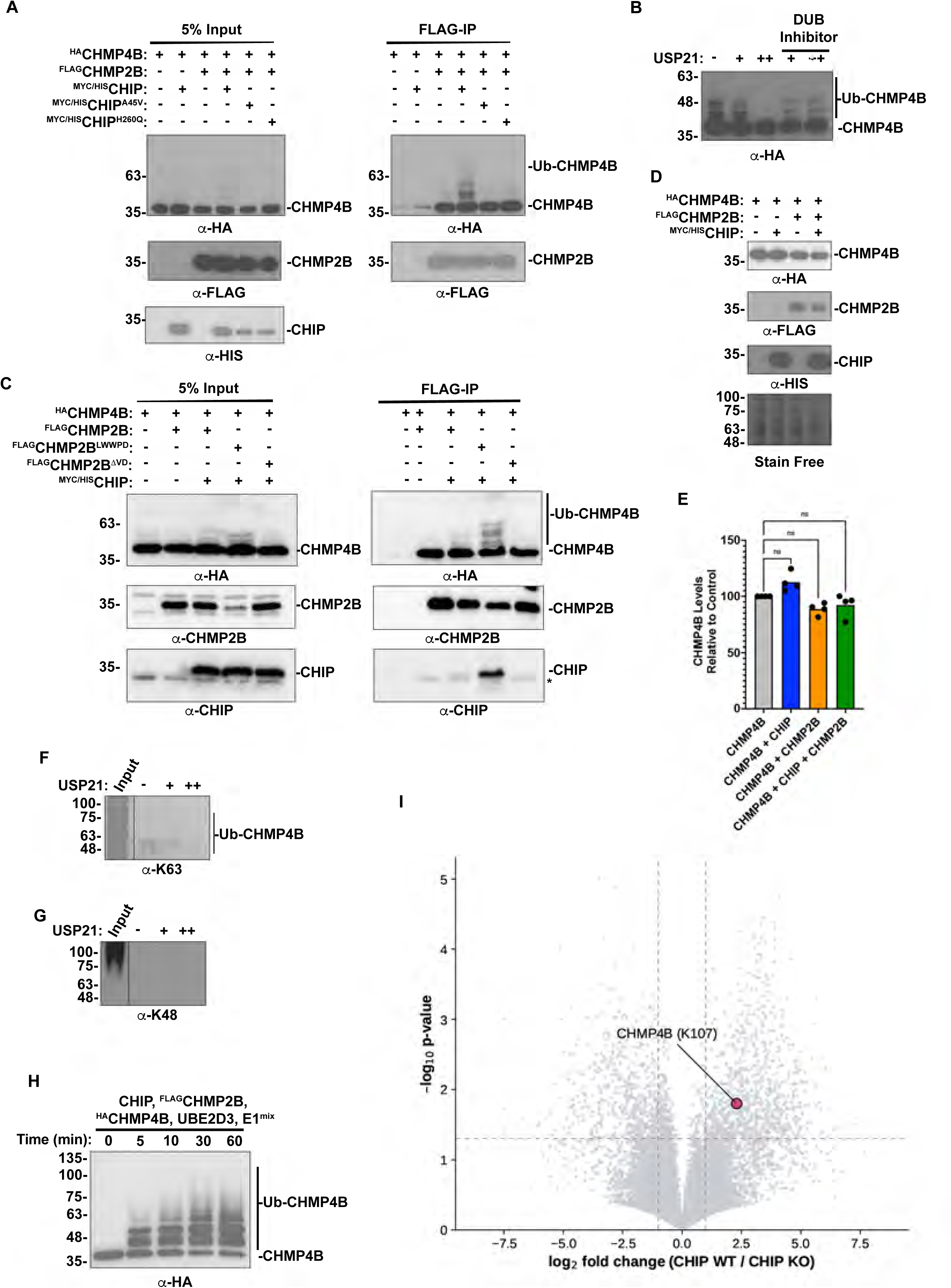
**CHMP2B is a CAspR protein that targets CHMP4B for ubiquitination by CHIP A.** The CHIP·CHMP2B E3 ubiquitin ligase complex ubiquitinates CHMP4B in a manner dependent upon the TPR domain and E3 ligase activity of CHIP. HEK293T cells were co-transfected with plasmids expressing the indicated proteins for 48 hours prior to collection, lysis, and immunoprecipitation with α-FLAG beads. Samples were then analyzed by SDS-PAGE and western blotting with the indicated antibodies. Higher molecular weight species were present on ^HA^CHMP4B when ^FLAG^CHMP2B was pulled down in the presence of wild-type CHIP but not with a SCA48 mutant variant of CHIP that disrupts the TPR domain or when the U-box is mutated (n=3). **B.** CHMP4B is ubiquitinated by the CHIP/CHMP2B E3 ligase complex. HEK293T cells were transfected with ^MYC/HIS^CHIP, ^FLAG^CHMP2B, and ^HA^CHMP4B for 48 hours prior to collection, lysis, and immunoprecipitation with α-FLAG beads. Samples were then washed two times with RIPA buffer and then one time with PBS prior to addition of either 5nM (+) or 50nM (+) recombinant USP21 that was either untreated or treated for one hour with deubiquitinating enzyme (DUB) inhibitors. Samples were then incubated at 37°C for 30 minutes prior to analysis by SDS-PAGE and western blotting (n=3). **C.** The ubiquitination levels of CHMP4B are correlated with the affinity of CHIP for CHMP2B. HEK293T cells were co-transfected with plasmids expressing the indicated proteins for 48 hours prior to collection, lysis, and immunoprecipitation with α-FLAG beads. Samples were then analyzed by SDS-PAGE and western blotting with the indicated antibodies. Higher molecular weight species were present on ^HA^CHMP4B when ^FLAG^CHMP2B was pulled down in the presence of wild-type CHIP, was increased with the ^FLAG^CHMP2B^LWWPD^ mutant that has increased affinity for CHIP and decreased with ^FLAG^CHMP2B^ΔVD^ that has decreased affinity for CHIP (n=3). **D.** Ubiquitination of CHMP4B by CHIP·CHMP2B does not decrease steady state levels of CHMP4B. HEK293T cells were transfected with plasmids that encode the proteins indicated for 48 hours prior to lysis and analysis by SDS-PAGE and western blotting with the indicated antibodies (n=3). **E.** Quantification of **D. F,G.** CHMP4B is ubiquitinated by K63-linked polyubiquitin chains. Similar to B except samples were probed with K63 (**F**) or K48 (**G**) selective antibodies (n=3). **H.** *In vitro* reconstitution of CHMP4B ubiquitination by CHIP·CHMP2B. HEK293T cells were transfected with constructs that encode ^FLAG^CHMP2B and ^HA^CHMP4B for 48 hours prior to α-FLAG pull down. Beads were then washed two times with RIPA buffer and then once with PBS prior to addition of recombinant CHIP, E1, UBE2D3, Ub, and ATP/MgCl_2_. Samples were incubated for the times indicated prior to analysis by SDS-PAGE and western blotting (n=3). **I.** Identification of a ubiquitinated CHMP4B peptide that is decreased in CHIP knockout (KO) fibroblasts. CHIP-KO mouse embryonic fibroblasts (MEFs) stably expressing either CHIP or mCherry as a negative control were used for di-gly profiling. Two ubiquitinated CHMP4B peptides were identified in the data set and one peptide containing K107 was found to be decreased 4.92 fold in cells lacking CHIP (n=3).

To test whether the strength of the CHMP2B-CHIP interaction governs the extent of CHMP4B ubiquitination, we tuned the affinity of the CHMP2B C-terminus for the CHIP TPR domain. We generated a CHMP2B variant bearing a higher-affinity C-terminus (CHMP2B^LWWPD^)^9^, which binds CHIP more tightly than wild-type CHMP2B, and a variant lacking the terminal residues required for carboxylate-clamp engagement (CHMP2B^ΔVD^), which binds with reduced affinity (Figure 2b,d,f-h), and compared both with wild-type CHMP2B. The amount of CHIP recovered matched C-terminal affinity with more CHIP co-immunoprecipitated with CHMP2B^LWWPD^ than with wild-type CHMP2B, and less with CHMP2B^ΔVD^ (Figure 4c). CHMP4B ubiquitination followed the same trend, increasing with CHMP2B^LWWPD^ and decreasing with CHMP2B^ΔVD^ (Figure 4c). Thus, the extent of CHMP4B ubiquitination matches the affinity of the CHMP2B-CHIP interaction, consistent with CHMP2B recruiting CHIP to direct ubiquitination of CHMP4B.

We next asked whether this ubiquitination alters the steady-state level of CHMP4B. Transfecting cells with CHMP4B together with CHIP, CHMP2B, or both, we found CHMP4B levels remained unchanged in each condition, indicating that ubiquitination of CHMP4B by CHIP·CHMP2B does not cause a decrease in CHMP4B steady state levels (Figure 4d,e). We also performed whole cell proteomics and found that CHMP4B levels actually increased by 16% in cells expressing CHIP compared to CHIP knockout cells (Figure EV 4c,d). CHIP cooperates with the E2 ubiquitin-conjugating enzyme UBE2N to attach K63-linked ubiquitin chains to its substrates^22^. To determine whether CHIP·CHMP2B modifies CHMP4B with K63-linked chains, we transfected cells with CHMP4B, CHIP, and CHMP2B, performed anti-FLAG immunoprecipitations, and blotted with linkage-specific antibodies against K63- and K48-linked ubiquitin. We detected signal at the expected molecular weight with the K63-specific antibody but not the K48-specific antibody (Figure 4f,g). Importantly, these bands decreased upon USP21 treatment, consistent with CHMP4B being modified with K63-linked ubiquitin chains (Figure 4f). Next, to confirm that CHIP directly ubiquitinates CHMP4B, we performed *in vitro* ubiquitination assays and found that CHIP stimulated CHMP4B ubiquitination in a reconstituted system (Figure 4h). Finally, to confirm that CHMP4B ubiquitination is altered in cells by CHIP we performed di-gly profiling in CHIP knockout fibroblasts re-expressing either CHIP or mCherry as control. Consistent with CHIP-dependent ubiquitination of CHMP4B we identified two modified peptides with one peptide whose abundance decreased 4.92-fold in the absence of CHIP (Figure 4i). Together, these data identify CHMP2B as a CAspR protein that confers substrate specificity to the E3 ligase CHIP.

### Mutations that cause SCA48 and FTD/ALS disrupt the CHIP/CHMP2B interaction

Mutations in the CHIP TPR domain that cause SCA48 largely map to the interface that stabilizes the packing between the first and second TPR repeats (Figure 1a), whereas most FTD/ALS-causing mutations in CHMP2B truncate its C-terminus (Figure 5a). We therefore hypothesized that both the SCA48 TPR mutations in CHIP and the FTD/ALS C-terminal truncations in CHMP2B would disrupt the CHIP-CHMP2B interaction. To test this, we measured the interaction by fluorescence polarization (FP) and found that SCA48 mutations reduced the affinity of CHIP for the -ALGVD peptide (Figure 5b), and FTD/ALS mutations in CHMP2B likewise decreased binding to CHIP by FP (Figure 5c). Consistent with these results, wild-type CHMP2B, but not FTD/ALS-mutant CHMP2B, effectively outcompeted the Hsp70 r-PTIEEVD peptide prebound to CHIP (Figure 5d). Both SCA48 mutations in CHIP and FTD/ALS mutations in CHMP2B also reduced ubiquitination of CHMP2B by CHIP, consistent with a decreased CHIP-CHMP2B interaction for these disease variants (Figure EV 5a,b). Finally, to test whether disrupting the CHMP2B C-terminus blocks ubiquitination of CHMP4B, we performed co-immunoprecipitations with wild-type or FTD/ALS-mutant CHMP2B. As with the SCA48 mutations, wild-type CHMP2B, but not FTD/ALS-mutant CHMP2B, supported ubiquitination of CHMP4B in cells (Figure 5e). Together, these data indicate that SCA48 and CHMP2B-associated FTD/ALS share a common defect: impaired CHIP·CHMP2B interaction and, consequently, reduced ubiquitination of CHMP4B (Figure 5f).

**Figure 5:**
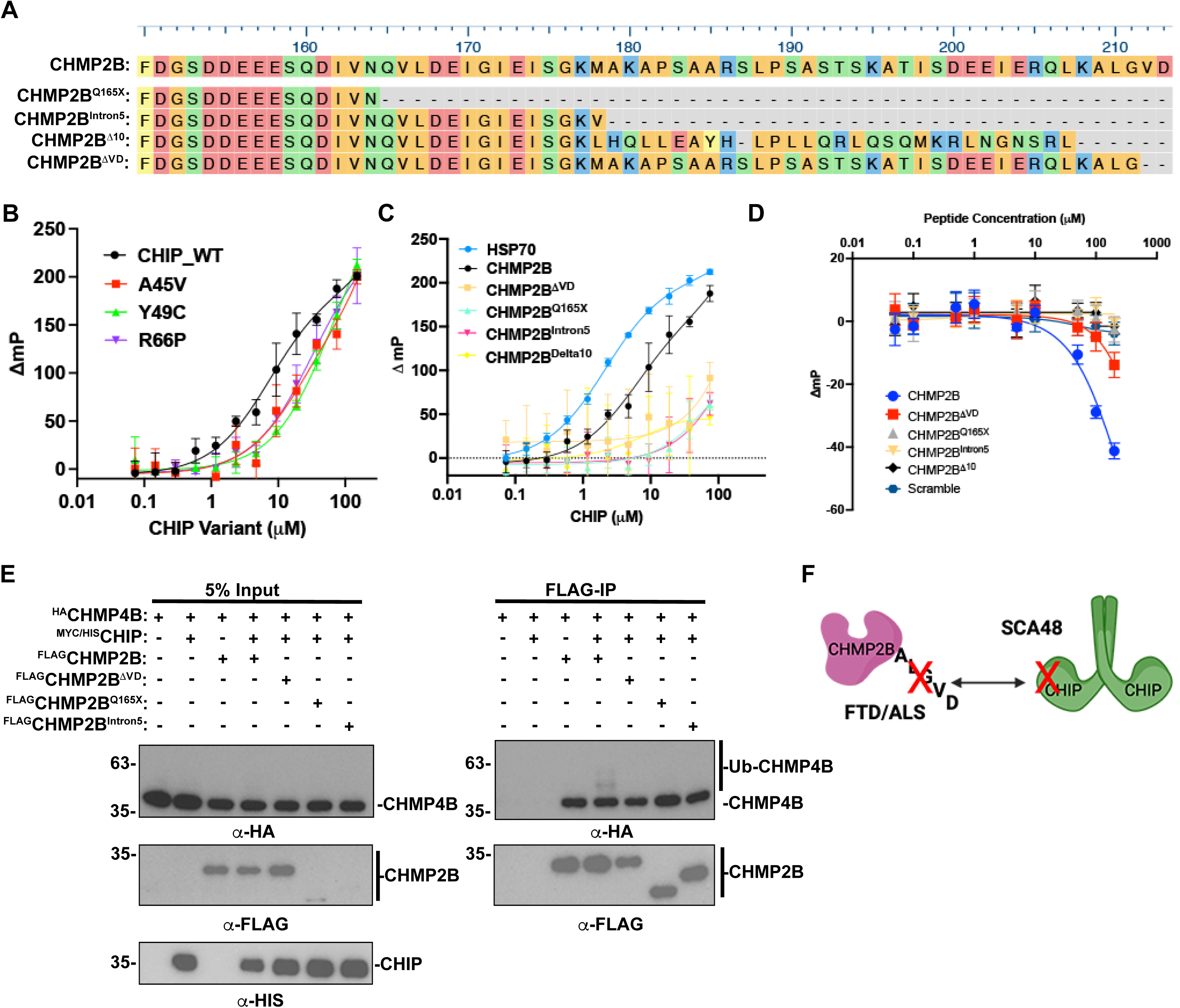
**Mutations in CHMP2B that cause FTD and mutations in CHIP that cause SCA48 disrupt the formation of the CHIP·CHMP2B E3 ligase complex A.** Schematic of wild type and FTD-mutant CHMP2B variants highlight the conservation of the charged region (red) but altered C-termini. **B.** SCA48 mutants have decreased affinity for a peptide that mimics the C-termini of CHMP2B (-ALGVD). Increasing concentrations of recombinant wild type or SCA48 mutant CHIP were incubated with Rhodamine-B labeled peptides that mimics the C-terminus of CHMP2B. Samples were incubated at 37°C for 30 minutes prior to being analyzed (n=3) (K_d_ = 7.2 µM [95% CI, 4.0-13.2 μM] for CHIP; 20.7 µM [95% CI, 8.6-58.5 μM] for A45V; K_d_ = 60.2 µM [95% CI, 25.2-222.4 μM] for Y49C; 30.3 µM [95% CI, 14.7-70.3 μM] for R66P). **C.** FTD causing mutations that abrogate the C-termini of CHMP2B have decreased affinity for CHIP. Increasing concentrations of recombinant wild type CHIP was incubated with rhodamine-B labeled peptides that mimic the C-terminus of CHMP2B, CHMP2B^ΔVD^, or FTD causing CHMP2B variants. Samples were incubated at 37°C for 30 minutes prior to being analyzed (n=3). **D.** The C-termini of wildtype, but not FTD-mutant CHMP2B, competes with the C-termini of HSP70 for binding to CHIP. Five amino acid long peptides that mimic the C-terminus of CHMP2B, CHMP2B^ΔVD^, or FTD mutant CHMP2B were added to a preformed r-IEEVD/CHIP mixture (n=3). Wild-type but not mutant CHMP2B peptide was able to compete for binding to CHIP with HSP70 peptide **E.** C-terminal mutations in CHMP2B that cause FTD disrupt ubiquitination of CHMP4B by CHIP. HEK293T cells were co-transfected with plasmids expressing the indicated proteins for 48 hours prior to collection, lysis, and immunoprecipitation with α-FLAG beads. Samples were then analyzed by SDS-PAGE and western blotting with the indicated antibodies. Higher molecular weight species were present on ^HA^CHMP4B when ^FLAG^CHMP2B, but not with FTD/ALS-causing ^FLAG^CHMP2B mutants (n=3). **F.** Hypothetical model for how reciprocal mutations in CHMP2B and CHIP may cause FTD and SCA48 respectively by disrupting the formation of the CHIP·CHMP2B E3 ligase complex.

### Expression of SCA48-mutant CHIP produces aberrant endo-lysosomal morphology

CHMP2B is a subunit of the endosomal sorting complex required for transport III (ESCRT-III), which mediates membrane scission^23^. C-terminal truncations of CHMP2B that cause FTD/ALS lead to the accumulation of aberrant endo-lysosomal morphology^24^. Because both the CHMP2B and CHIP disease mutations disrupt the CHIP-CHMP2B interaction, we hypothesized that SCA48-mutant CHIP might likewise produce aberrant endo-lysosomal morphology. To test this, we generated stable cell lines expressing either ^GFP^CHIP or SCA48-mutant ^GFP^CHIP (^GFP^CHIP^A45V^) and imaged live cells. Cells expressing ^GFP^CHIP^A45V^ contained large spherical structures, not present in cells expressing ^GFP^CHIP (Figure 6a). To determine whether these corresponded to the enlarged endo-lysosomal morphology observed with CHMP2B mutants, we co-expressed RFP-tagged endocytic markers with ^GFP^CHIP or ^GFP^CHIP^A45V^. The late endosome marker Rab7 and the lysosomal marker LAMP1, but not the early endosome marker Rab5, accumulated around these structures, consistent with SCA48-mutant CHIP driving the accumulation of enlarged late endo-lysosomal compartments (Figure 6b,c). Together, these data indicate that SCA48-mutant CHIP causes aberrant endo-lysosomal morphology similar to those produced by FTD/ALS-mutant CHMP2B.

**Figure 6:**
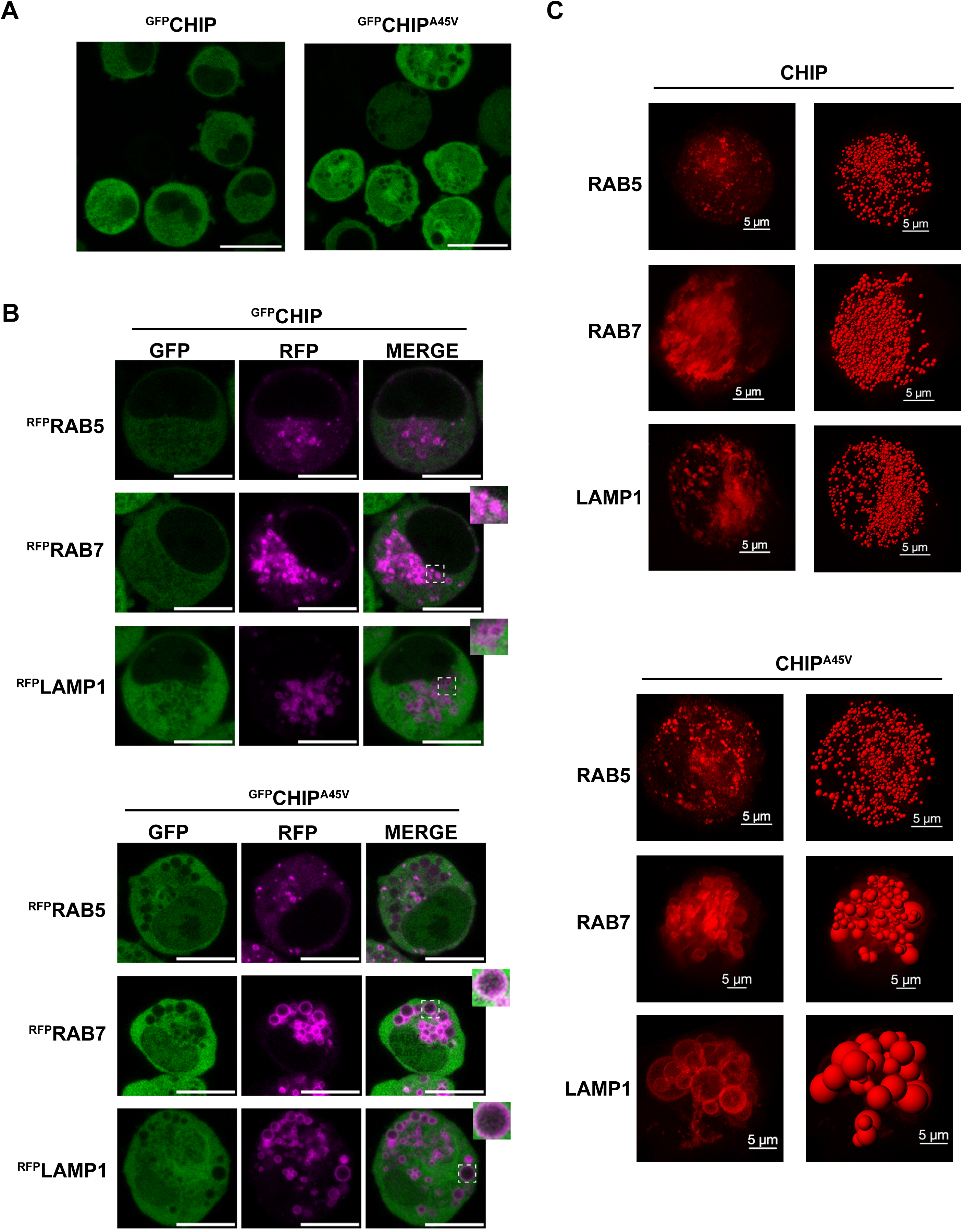
**Expression of SCA48 mutant CHIP results in an aberrant endo-lysosomal phenotype A.** Expression of SCA48 mutant CHIP results in the presence of large spherical structures in cells. K562 cells were electroporated with either ^GFP^CHIP or the SCA48 causing mutant ^GFP^CHIP^A45V^ prior to imaging with confocal microscopy. The expression of ^GFP^CHIP^A45V^ resulted in the appearance of enlarged spherical structures (scale bar = 20μm; representative image shown [n=3])**. B.** Expression of ^GFP^CHIP^A45V^ results in the presence of aberrant late endocytic structures. K562 cells were electroporated with ^GFP^CHIP or ^GFP^CHIP^A45V^ and either the early endosomal marker ^RFP^Rab5, the late endosomal marker ^RFP^Rab7, or the lysosomal marker ^RFP^LAMP1 prior to confocal microscopy. The enlarged vesicles were positive for both ^RFP^Rab7 and ^RFP^LAMP1 consistent with them being endo-lysosomes (scale bar = 10μm; representative image shown [n=3]). **C.** The ^RFP^Rab7 and ^RFP^LAMP1 positive endo-lysosomal structures form large spherical structures in cells. Confocal microscopy was used to capture Z-stack images of cells expressing ^GFP^CHIP or ^GFP^CHIP^A45V^ and either ^RFP^Rab5, ^RFP^Rab7, or ^RFP^LAMP1. Imaris cell suite was then utilized to create 3D renderings of ^RFP^Rab5, ^RFP^Rab7, or ^RFP^LAMP1 positive structures (scale bar = 5μm; representative image shown [n=3]).

### Restoration of the CHIP/CHMP2B interaction corrects defects in CHMP4B ubiquitination and prevents the accumulation of aberrant endo-lysosomal morphology

Our data are consistent with CHMP2B acting as a CAspR protein that confers substrate specificity to the E3 ligase CHIP and directs ubiquitination of CHMP4B. Because SCA48-causing mutations in CHIP and FTD/ALS-causing mutations in CHMP2B both disrupt the CHIP-CHMP2B interaction, we reasoned that restoring the interaction might prevent the phenotypes caused by the mutant proteins. The structural consequences of the SCA48 mutations are not known, so we instead took advantage of the fact that the FTD/ALS mutations alter the CHMP2B C-terminus, deleting the terminal -ALGVD motif. We hypothesized that restoring this motif to mutant CHMP2B would recover some affinity for CHIP, rescue CHMP4B ubiquitination, and prevent the accumulation of aberrant endo-lysosomal morphology. To test this, we repeated the CHMP4B co-immunoprecipitations and asked whether fusing -ALGVD to the C-terminus of CHMP2B^Q165X^ or CHMP2B^Intron5^ restored CHMP4B ubiquitination in the presence of CHIP. Adding -ALGVD to mutant CHMP2B restored CHMP4B ubiquitination (Figure 7a). We next asked whether this also corrected the defects in endo-lysosomal morphology. We co-transfected cells with CHMP2B^Q165X^, with or without the -ALGVD extension, together with GFP to visualize enlarged endo-lysosomes. As previously reported, CHMP2B^Q165X^ produced aberrant Rab7- and LAMP1-positive endo-lysosomes (Figure 7b,c). Strikingly, adding -ALGVD to CHMP2B^Q165X^ prevented their accumulation (Figure 7b,c). Together, these data indicate that restoring the CHIP-CHMP2B interaction is sufficient to prevent the morphological defects caused by FTD/ALS CHMP2B mutations.

**Figure 7:**
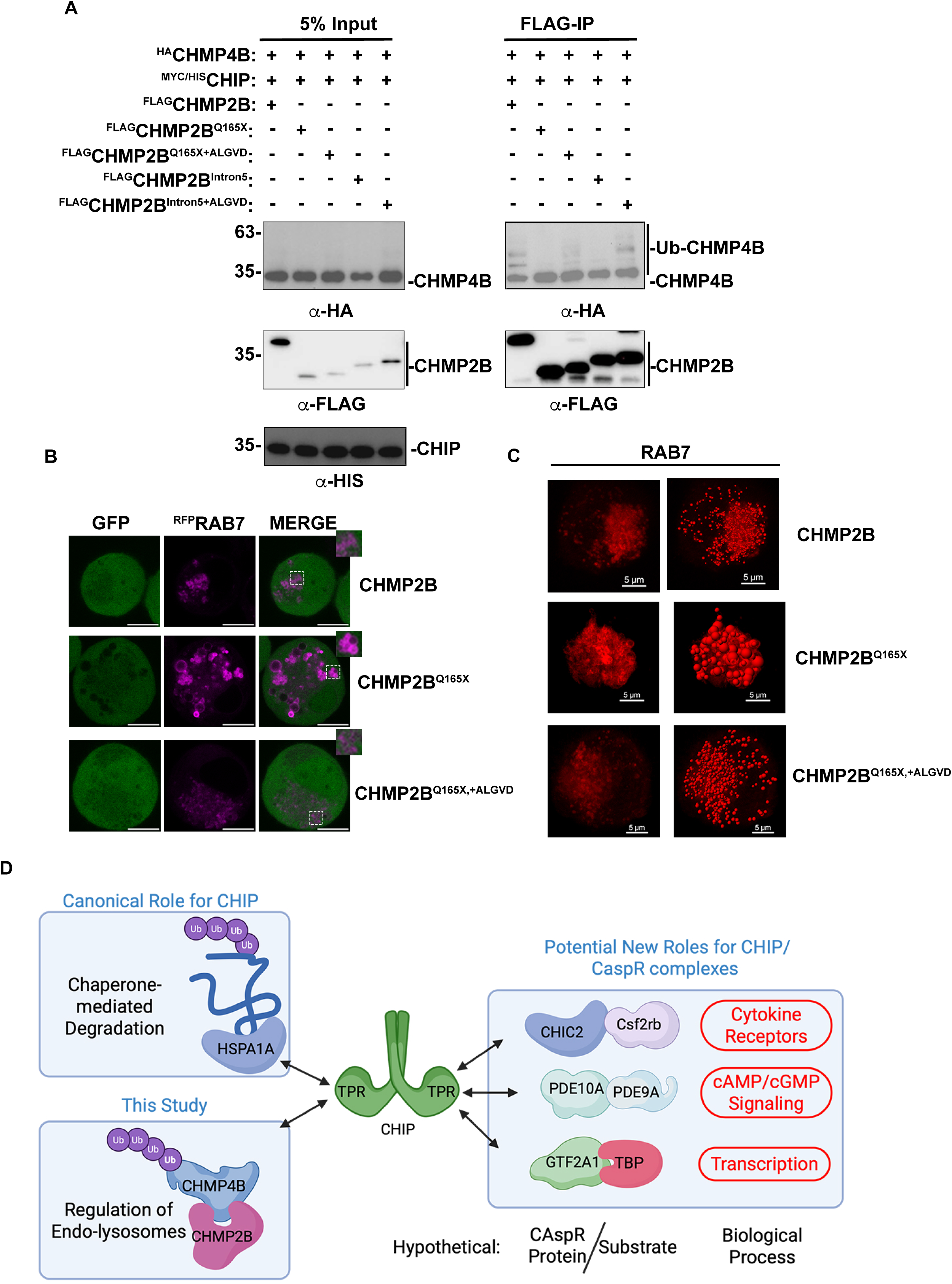
**Restoration of the CHIP·CHMP2B interaction restores ubiquitination of CHMP4B and improves disease phenotypes associated with expression of FTD-mutant CHMP2B. A.** Addition of a C-terminal -ALGVD sequence is sufficient to rescue ubiquitination of CHMP4B by the CHIP·CHMP2B complex. HEK293T cells were transfected with plasmids expressing ^HA^CHMP4B and ^MYC/HIS^CHIP and either ^FLAG^CHMP2B, the FTD-mutant variants ^FLAG^CHMP2B^Q165x^ and ^FLAG^CHMP2B^Intron5^, or the FTD-mutant variants with a C-terminal -ALGVD sequence added back. Forty-eight hours after transfection cells were lysed and α-FLAG immunoprecipitations were performed. Samples were analyzed by SDS-PAGE and western blotting with the indicated antibodies (n =3). **B.** Addition of the ALGVD sequence to mutant CHMP2B prevents accumulation of aberrant endo-lysosomes (scale bar = 10μm; representative image shown [n=3]). **C.** The ^RFP^Rab7 positive endo-lysosomal structures form large spherical structures in cells. Confocal microscopy was used to capture Z-stack images of cells expressing GFP, ^RFP^Rab7 and either ^FLAG^CHMP2B^Q165X^ or ^FLAG^CHMP2B^Q165X,+ALGVD^. Imaris cell suite was then utilized to create 3D renderings of ^RFP^Rab7 positive structures (scale bar = 5μm; representative image shown [n=3]). **D.** Hypothetical model of CHIP/CAspR complexes that may regulate some of the protective effects of CHIP against cellular stress.

## Discussion

We find that in addition to chaperones CHIP can also use a non-chaperone protein as a substrate adaptor to direct its specificity. CHMP2B, a protein that when mutated causes FTD/ALS, binds the CHIP TPR domain through a free C-terminal aspartate (a CAspR protein) and recruits CHIP to ubiquitinate the ESCRT-III subunit CHMP4B (Figure 7d). CHMP2B engages the TPR domain through both its C-terminal -ALGVD motif and an upstream charged region, allowing it to compete with chaperones for CHIP. Disease-causing mutations in CHIP (SCA48) and CHMP2B (FTD/ALS) disrupt this interaction and impair CHMP4B ubiquitination, and this correlates with the accumulation of aberrant endo-lysosomal structures. Restoring a C-terminal -ALGVD motif to truncated CHMP2B is sufficient to restore both CHMP4B ubiquitination and normal endo-lysosomal morphology, linking the CHIP·CHMP2B interaction to this phenotype.

A key question is how CHMP2B, and CAspR proteins in general, engage CHIP in cells given the high concentrations of Hsp70 and Hsp90 that also occupy the TPR domain. One potential answer is bivalency that we have observed between the TPR domain of CHIP and CHMP2B. CHMP2B contacts the TPR domain through two regions, its carboxylate-clamp-engaging -ALGVD C-termini and an upstream charged region, which together outcompete chaperones far more effectively than either does alone and raise the effective affinity of an otherwise weak interaction. This avidity-based recognition may be a general strategy among CAspR proteins, tuning affinity through sequences upstream of the terminal aspartate, much as residues flanking the chaperone-EEVD motif strengthen chaperone binding. The pool of CHIP available for CAspR engagement is also unlikely to be fixed, as phosphorylation of the C-terminal tail of Hsp70 is known to decrease its affinity for CHIP^25^ and would free CHIP to engage CAspR proteins. Local co-concentration of CHIP and CHMP2B on ESCRT-III-containing membranes could further favor complex formation.

CHMP2B and CHMP4B are integral members of the heteromeric ESCRT-III complex that is a key regulator of endocytic sorting and multi-vesicular body (MVB) formation ^26^. CHMP4B plays a critical role in the ESCRT-III complex recruiting proteins including TSG101 and ALIX that are necessary for efficient function of the ESCRT-III complex. Interestingly, both TSG101 and ALIX have been found to encode a motif that binds K63-linked ubiquitin chains ^27, 28^. Here we find that CHMP4B is polyubiquitinated with K63-linked ubiquitin chains (Figure 4). While the role of CHMP4B ubiquitination is unknown one possibility to be tested is that it may serve as a second binding site for TSG101 or ALIX to promote their recruitment to ubiquitinated CHMP4B. In the future, to fully elucidate the role of ubiquitination of CHMP4B it will be important to develop variants of CHMP4B that are not ubiquitinated. However, this is especially challenging in the case of CHMP4B as over 14% of its residues are lysine or arginine, the sites of trypsin cleavage, making it a poor substrate for proteomic studies. Consistent with this we only detected 10 of the 26 lysines present in CHMP4B in whole cell proteomics, and the one peptide that we detected with decreased ubiquitination sits in proximity to additional lysines that can often themselves become substrates when a single lysine is mutated^29^. However, our rescue experiment (Figure 7a-c) provides the strongest available evidence linking the CHIP·CHMP2B interaction to endo-lysosomal integrity.

Our findings also suggest a novel role for CHIP and CHMP2B in regulating endo-lysosomal morphology. Previously, CHIP and UBE2N, an E2 that generates K63-linked chains, were found to be required for growth hormone receptor endocytosis^22^. The insulin receptor (INSR) and p53 are also degraded in an endocytosis-dependent manner that is mediated by CHIP^30, 31^. In both of these cases, direct ubiquitination of the INSR and p53 by CHIP was required for CHIP-mediated endocytosis and degradation. In addition, CHIP has been implicated in the lysosomal degradation of additional proteins which is consistent with our findings that CHIP plays a general role in mediating endocytic processes^32^.

We have found that CHIP and CHMP2B form a complex, that mutations in the TPR domain of CHIP and deletion of the CHMP2B C-terminus result in a compromised interaction, and both mutations result in aberrant endo-lysosomal morphology that may result in lysosomal dysfunction. Of note, the same mutations that disrupt this interaction cause either SCA48 or FTD/ALS. This is particularly interesting because patients with mutations in CHIP that cause SCA48 have cognitive defects that have been misdiagnosed as FTD^33^. One possibility is that mutations in CHIP disrupt this endocytic pathway, either by failing to recruit CHMP2B in the case of TPR mutations or by reducing CHMP4B ubiquitination in the case of U-box mutations, though whether reduced CHMP4B ubiquitination is itself responsible for the phenotype remains to be tested. Because the present study was carried out in reconstituted and cellular systems, extending these findings to neuronal models and *in vivo* will be an important next step in defining how disruption of the CHIP·CHMP2B pathway contributes to neurodegeneration in SCA48 and FTD/ALS.

Finally, while this study has focused on CHMP2B as a substrate adaptor for CHIP, we identified nearly 30 additional proteins that may serve a similar role. Among these proteins, TMEM185B and TXLNG have appeared in additional screens as CHIP interacting proteins^34–36^. Additional literature supports the role for cofactors competing with Hsp70 for the TPR domain of CHIP. CHIC2 was previously identified to bind to the TPR domain of CHIP, and CHIP and CHIC2 were found to be necessary for targeting CSF2RB for degradation^11^. In addition to CHIC2, our study identified GTF2A1 as a CHIP interactor (Figure 1, Figure 7d). This is of particular interest because GTF2A1 binds to TATA box binding protein (TBP), and a genetic interaction has been identified connecting CHIP and TBP in patients with CHIP mutations and intermediate polyglutamine expansion in TBP^37^. Potentially GTF2A1 may act as a substrate adaptor recruiting TBP to CHIP explaining this genetic interaction. Moving forward it will be important to identify additional proteins that function as substrate adaptors for CHIP to determine if this phenomenon is more generalizable.

## Acknowledgments

We would like to thank Dr. Ron Venters and the Duke NMR center for assistance in collecting NMR data. We also thank the Greg Waitt and Tricia Ho within the Duke University School of Medicine’s Proteomics and Metabolomics Core Facility. This study was supported by R35GM119544, a Whitehead Scholar award, a Translating Duke Health Award, and a National Ataxia Foundation Seed Grant to K.M.S. This study was also supported by tuition and salary support from the United States Army for R.R. Biorender was utilized to generate Figures 1b, 1f, 2a, 5f, and 7d.

## Author contributions

Conceptualization, R.R. and K.M.S.; investigation, R.R., J.T.V., G.W. R.M., H.H., J.B.S., E.S.; formal analysis, J.T.V., R.R., R.M., E.S., K.M.S; methodology, R.R., J.T.V., G.W., R.M., J.B.S., E.S., K.M.S; writing original draft, R.R.; review and editing, all authors.; funding acquisition, K.M.S.; supervision, K.M.S.

## Data Availability

The mass spectrometry proteomics data have been deposited in the ProteomeXchange Consortium via the PRIDE partner repository with the dataset identifier PXD064489. Plasmids generated in this study are available from the corresponding author. All other data supporting the findings are available within the article and its supplementary information.

## Experimental Procedures / Method Details

### Cell lines

HEK293T cells and mouse embryonic fibroblasts (MEFs) were grown in DMEM media (11995065, Gibco) supplemented with 10% (v/v) FBS (SH30396.03, Cytiva), 1% (v/v) Penicillin/Streptomycin, and 1% (v/v) Non-Essential Amino Acids (NEAA) (11140-050, Gibco). Cells were grown in adherent cultures in 10cm tissue-culture treated dishes (Bio-Lite, Thermo Fisher) at 37°C, 5% CO_2_. HEK293T cells were purchased from the Duke University Cell Culture Facility. MEF WT and MEF CHIP-KO cells were a gift from Schisler lab.

K562 cells were grown in IMDM media (12440053, Gibco) supplemented with 10% (v/v) FBS. Cells were grown in 750mL tissue-treated flasks (25208, GenClone) or 10cm tissue-culture treated dishes (Bio-Lite, Thermo Fisher) at 37°C, 5% CO_2_. K562 cells were purchased from the Duke University Cell Culture Facility. All cell types are mycoplasma tested every 90 days.

### CHIPScore and pLogo Analysis

C-terminal sequence enrichment among proteins proximal to the CHIP TPR domain was visualized using pLogo^13^ by aligning C-termini at the terminal residue against the human proteome, with the red line denoting the P < 0.05 significance threshold. To prioritize candidate CAspR proteins, each enriched protein was assigned a CHIP score reflecting how closely its C-terminal sequence matched the CHIP TPR-domain binding preferences, scoring the terminal aspartate together with the position-specific preferences at P2–P5 defined by positional-scanning studies^9^. Proteins were then ranked by CHIP score, and the highest-scoring candidates are reported.

### SDS-PAGE and Western blot analysis

Samples were combined with Laemmli buffer supplemented with β-ME and boiled at 100°C for 4 minutes unless otherwise indicated. Samples were run on 4-20% Tris-glycine gradient gels in SDS-PAGE running buffer (25mM Tris, 192mM glycine, 0.1% (w/v) SDS) at 185V for 1 hour. For Western blot analysis, gels were transferred onto PVDF membrane (1620177, Bio-Rad) using Criterion transfer apparatus (Bio-Rad) in transfer buffer (25mM Tris, 192mM glycine, 20% (v/v) methanol) either at 30V for 12 hours (overnight) or at 100V for 1 hour. Western blots were blocked in 5% milk in TBST (20mM Tris, 150mM NaCl, 0.1% Tween-20, pH 7.6) for at least 30 minutes, then incubated with primary antibody diluted in 5% milk in TBST solution either 1 hour at room temperature or overnight at 4°C. Western blots were then washed for 10 minutes with TBST three times and incubated with respective secondary antibodies 1-3 hours at room temperature. Western blots were then washed for 10 minutes with TBST three times and developed by incubating with ECL buffer (50mM Na_2_HPO_4_, 50mM Na_2_CO_3_, 10mM NaBO_3_·_4_H2O, 250mM luminol, 90mM coumaric acid, pH 9.5) for 2-5 minutes prior to imaging (ChemiDoc, Bio-Rad).

Anti-HSP70 (pAb, PA5-28003, Invitrogen), anti-CHIP (mAB, C3B6, Cell Signaling), anti-Ub (mAb, P4D1, Cell Signaling), anti-CHMP2B (pAb 12527-1-AP Proteintech), anti-CHMP2B (mAb MA5-36184 Invitrogen), anti-CHMP4B (pAb, 42466S, Cell Signaling), anti-HA (mAb, C29F4, Cell Signaling), anti-FLAG (mAb, D6W5B, Cell Signaling), anti-6xHis (mAb, MA1-21315, Invitrogen), anti-tubulin (mAb, E7, DSHB), anti-ubiquitin K48-linkage specific (mAb, EP8589, AbCam), anti-ubiqutin K63-linkage specific (mAb, EPR8590-448, AbCam) primary antibodies were diluted 1:1000 (v/v). Anti-tubulin was diluted 1:100 (v/v). Goat-anti-mouse-HRP (Jackson ImmunoResearch) and goat-anti-rabbit-HRP (Jackson ImmunoResearch) secondary antibodies were diluted 1:5000 (v/v) in TBST.

### Recombinant protein expression and purification

Recombinant proteins were purified from BL21 (DE3) or Rosetta as previously described ^12, 38–41^. Overnight cultures were inoculated in 10mL LB supplemented with 100mg/mL carbenicillin or 50mg/mL kanamycin. Twenty-five mg/mL chloramphenicol was supplemented with Rosetta cells. Cultures were then incubated at 37°C with 200rpm orbital shaking overnight. The next day the overnight cultures were added to one liter LB supplemented with respective antibiotics and grown to an OD600 of 0.6-0.8. Pre-induction samples were taken, then the 1L LB culture was induced with 1mM IPTG at 16°C with 200rpm orbital shaking overnight.

For purification of ^GST^CHIP variants bacteria were lysed in NETN buffer (50mM Tris, 150mM NaCl, 0.5% IGEPAL, pH 7.5) supplemented with 1mM DTT, 5µg/mL aprotinin, 1mg/mL leupeptin, and 1:1000 supersaturated PMSF. Cell lysates were then sonicated (Branson) at power output of 5 for 3 times for 30 seconds each time. Sonicated lysates were then centrifuged at 12,000 rpm for 30 minutes at 4°C prior to addition of 500µL glutathione agarose beads (GoldBio) and tumbling for 3 hours. The glutathione beads were then washed three times with NETN and three more times with 1x phosphate buffered saline (46-013-CM, Corning) supplemented with 1mM DTT prior to addition of H3C protease to cleave the GST tag. Each fraction was analyzed using SDS-PAGE gel and Coomassie stain. Protein fractions were combined and concentrated (Sartorius) by spinning at 4000g for 20 minutes-1 hour. H3C protease was purified as previously described^42^.

For purification of UBE2D3 proteins, bacteria were lysed in MES lysis buffer (30mM MES, pH 6.0), supplemented with 1mM DTT, 5mg/mL aprotinin, 1mg/mL leupeptin, and 1:1000 supersaturated PMSF. Cell lysates were then sonicated (Branson) at power output 5 3 times for 30 seconds each time. Sonicated lysates were then centrifuged at 12,000rpm for 30 minutes at 4°C prior to application onto SP-sepharose column equilibrated with 3 column volumes of MES lysis buffer. Unbound proteins were washed with 5 column volumes of MES lysis buffer. Then bound proteins were eluted using AKTA Start Protein Purification System (Cytiva) at salt gradient from 0% to 100% MES elution buffer (30mM MES, 500mM NaCl, pH 6.0) supplemented with 2mM DTT and 1:1000 (v/v) supersaturated PMSF. Each fraction was analyzed by SDS-PAGE gel and Coomassie stain. Fractions with protein of interest were further purified using size-exclusion chromatography (ENrich SEC 75, Bio-Rad). Each fraction was analyzed using SDS-PAGE gel and Coomassie stain. And protein fractions were combined and concentrated using concentrator (Sartorius) by spinning at 4000g for 20 minutes-1 hour.

For purification of 6x-His tagged UBE1 and USP21 (Addgene, #61585), bacteria were lysed in buffer A (50mM Tris, 1M NaCl, 0.5% (v/v) Triton-X100), supplemented with 1mM DTT, 5mg/mL aprotinin, 1mg/mL leupeptin, and 1:1000 supersaturated PMSF. Cell lysates were then sonicated (Branson) at power output 5 3 times for 30 seconds each time. Sonicated lysates were then centrifuged at 12,000 rpm for 30 minutes at 4°C prior to addition of 500µL of Ni-HTC beads (GoldBio) and tumbling for 1 hour. The Ni-HTC beads were then washed three times with buffer A, three times with buffer B (50mM Tris, 1M NaCl, 20mM imidazole, pH 7.5), and three more times with buffer C (50mM Tris, 150mM NaCl, 20mM imidazole, pH 7.5) prior to elution 3 times each time with 500µL of elution buffer (50mM Tris, 150mM NaCl, 300mM imidazole, pH 7.5) and tumbling at 4°C for 15 minutes. Each elution fraction was analyzed using SDS-PAGE and Coomassie stain. Proteins were further purified using size-exclusion chromatography (Enrich SEC 650, Bio-Rad). Each fraction was analyzed using SDS-PAGE and Coomassie stain. Protein fractions were combined and concentrated (Sartorius) by spinning at 4000g to a final concentration at 10µM.

For purification of 6x-His tagged CHMP2B and CHMP2B mutants, bacteria were lysed in buffer A (50mM Tris, 1M NaCl, 0.5% (v/v) Triton-X100, 5% (v/v) glycerol), supplemented with 1mM DTT, 5mg/mL aprotinin, 1mg/mL leupeptin, and 1:1000 supersaturated PMSF. Cell lysates were then sonicated (Branson) at power output 5 3 times for 30 seconds each time. Sonicated lysates were then centrifuged at 12,000 rpm for 30 minutes at 4°C prior to addition of 500µL of Ni-HTC beads (GoldBio) and tumbling for 1 hour. The Ni-HTC beads were then washed three times with buffer A, three times with buffer B (50mM Tris, 1M NaCl, 20mM imidazole, 5% (v/v) glycerol pH 7.5, 1mM DTT), and three more times with buffer C (50mM Tris, 150mM NaCl, 20mM imidazole, 5% (v/v) glycerol pH 7.5, 1mM DTT) prior to elution 3 times each time with 500µL of elution buffer (50mM Tris, 150mM NaCl, 300mM imidazole, 5% (v/v) glycerol pH 7.5, 1mM DTT) and tumbling at 4°C for 15 minutes. Each elution fraction was analyzed using SDS-PAGE and Coomassie stain. Each fraction was analyzed using SDS-PAGE and Coomassie stain. Protein fractions were combined and concentrated (Sartorius) by spinning at 4000g for 20 minutes-1 hour.

For purification of ubiquitin, bacteria were lysed in ubiquitin lysis buffer (50mM Tris, 1mM EDTA, 0.05% (v/v) Tween-20, pH 7.6) supplemented with 1mM DTT, 5mg/mL aprotinin, 1mg/mL leupeptin, and 1:1000 supersaturated PMSF. Cell lysates were then sonicated (Branson) at power output 6 with 80% interval 3 times for 30 seconds each time. Sonicated lysates were then centrifuged at 12,000 rpm for 30 minutes at 4°C prior to dialyzing using dialysis tubing (Thermo Fisher) to 3.5L ubiquitin wash buffer (50mM sodium acetate, pH 4.5) twice at least 4 hours each time. Dialyzed samples were then centrifuged at 12,000 rpm for 30 minutes to remove precipitates. Centrifuged samples were then applied to SP-sepharose column equilibrated with 4 column volumes of ubiquitin wash buffer. Proteins were eluted with ubiquitin wash buffer supplemented with 50mM, 100mM, 200mM, 300mM, 400mM, and 500mM NaCl 3 times at each salt concentration. Fractions were analyzed using SDS-PAGE and Coomassie stain. Fractions with ubiquitin were concentrated using concentrator (Sartorius) by spinning at 4000g for to final a concentration of 20mg/mL. Concentrated proteins were further purified using size-exclusion chromatography (Enrich SEC 75, Bio-Rad). Each fraction was analyzed using SDS-PAGE and Coomassie stain. And protein fractions were combined and concentrated using concentrator (Sartorius) by spinning at 4000g to a final concentration of 10mM.

### *In vitro* ubiquitination assay

*In vitro* ubiquitination assays were performed as previously described ^38, 40, 41, 43^. For substrate ubiquitination, reaction mixtures with 1µM CHIP or mutant CHIP, 100nM E1, 1µM UBE2D3, 500nM HSP70, 1μM CHMP2B or mutant, indicated concentration of competitor, 5mM ATP, 5mM MgCl_2_, and 500µM Ub were prepared in a kinase buffer (50mM Tris, 50mM KCl, 0.2mM DTT, pH 7.5). Reactions were incubated at 37°C for comparison between CHIP^WT^, mutants, and competitors, for 1 hour or the indicated time, then stopped with the addition of 4x Laemmli buffer with β-ME and boiling. Proteins were separated using SDS-PAGE and visualized using Western blotting with the indicated antibodies. For analysis of CHMP4B ubiquitination HEK293T cells were transfected with ^FLAG^CHMP2B and ^HA^CHMP4B and a-FLAG immunoprecipitations were performed as described below..

### Fluorescence polarization assays

Fluorescence polarization assays were performed as previously described ^12, 40, 43^. Peptides were obtained from peptide2.0 and purified to 95% purity, and dissolved in DMSO prior to use. For binding assays, rhodamine B labeled peptides were diluted in FP buffer (50mM HEPES, 75mM NaCl, and 0.01% Triton X-100, pH 7.4) to a concentration of 40nM and 25μL was added to 384-well black flat-bottom assay plates. 25μL of CHIP was added for a final reaction volume of 50µL in each well to the indicated CHIP concentration and final concentration of HSP70 peptide of 20nM. Samples were incubated at the indicated temperatures for 30 minutes in the dark prior to taking measurements. For competition assays 40nM rhodamine labeled peptide was incubated with 4μM CHIP in FP buffer at a volume of 25μL in 384-well black flat-bottom assay plates. 25μL of competing peptide was added to each well to a final volume of 50μL and indicated competitor concentration. Samples were incubated at the indicated temperatures for 30 minutes in the dark prior to taking measurements. Data were analyzed by GraphPad Prism and are shown as average with standard deviation displayed.

### Transfection of cells

HEK293T cells were transfected with lipofectamine 3000 (L3000, Invitrogen) per the manufacturer protocol. HEK293T cells were grown on 12-well or 10-cm tissue-culture treated plates to 60-80% confluency. For 12-well transfection, 1µg of plasmid and 2µL of P3000 reagent were mixed with 50µL Opti-MEM media (11058-021, Gibco) while 1µL of lipofectamine was mixed with 50µL Opti-MEM media prior to incubation at room temperature for 5 minutes. Lipofectamine in Opti-MEM was then combined with plasmid DNA and P3000 reagent and allowed for incubation for 15 minutes at room temperature. Media was then changed on the cells and the DNA and lipofectamine mixture were applied. For 10cm dish transfection, 5µg plasmid DNA and 10µL P3000 reagent were mixed with 300µL Opti-MEM media, while lipofectamine was incubated with 300µL Opti-MEM, each incubated for 5 minutes. Then lipofectamine was combined with DNA and P3000 reagent and incubated for 15 minutes at room temperature. Media was then changed on the cells and the DNA and lipofectamine mixture were applied.

### NanoBiT assays

NanoBiT assays were performed following published protocols^12^. In short, HEK293T cells were grown in 12-well plates and transfected using lipofectamine P3000 (L3000, Invitrogen). Twenty-four hours post transfection cells were trypsinized, collected, and resuspended in 2mL OptiMEM (11058-02, Gibco). Next 100µL of cell suspension was plated on 96-well white flat-bottom tissue-culture treated plate (3917, Costar) and incubated at 37°C for 45 minutes. Nano-Glo Live Cell Reagent was prepared by mixing 1:20 (v/v) ratio of live cell substrate and Nano-Glo Live Cell buffer. 25µL of Nano-Glo Live Cell Reagent (Promega) was added to each well. Samples were shaken for 15 seconds and read for luminescence counts. Data were analyzed using GraphPad Prism.

### Electroporation and generation of clonal K562 lines

K562 cells were grown in IMDM (12440053, Gibco) supplemented with 10% fetal bovine serum (SH30396.03, Cytiva) in 750 mL tissue-culture flasks (25208, Genclone) to a density of ∼1×10⁶ cells/mL. Cells were centrifuged at 200 × g for 5 minutes and resuspended in IMDM (without FBS) to 1×10⁷ cells/mL. 300 µL of cells were transferred to a 2 mm electroporation cuvette (12358346, Bulldog Biosciences) and mixed with a total of 15 µg of plasmid. The mixture was left at room temperature for 15 minutes. Cells were gently resuspended and electroporated (Bio-Rad Gene Pulser Xcell) using the K562 preset exponential-decay protocol (155 V, 1000 µF, resistance ∞). Immediately after electroporation, cells were transferred to 1.7 mL microcentrifuge tubes and centrifuged at 13,000 rpm for 30 seconds to form a pellet. Cells were left pelleted for 20 minutes at room temperature, then plated in IMDM + 10% FBS at 5×10⁵ cells/mL and allowed to recover for 24 hours before replating in fresh medium at 1×10⁵ cells/mL. To generate stable clonal lines, single cells were isolated by image-based single-cell printing on a cellenONE (Cellenion). Clonal isolates were expanded and imaged, and GFP fluorescence intensity was quantified using FIJI software. Clones with comparable GFP intensity were selected to match expression of the GFP-CHIP constructs across conditions prior to use.

### Confocal microscopy

K562s were electroporated with GFP constructs as previously described. Twenty-four hours prior to imaging, 1ml of cells was re-plated at a concentration of 1×10^5^ cells/ml into one well of 4-well Lab-Tek II chamber slides (154526,Thermo Fisher). Cells were allowed to adhere and grow at 37°C 5% CO_2_ for 24 hours prior to confocal microscopy. Live cells were incubated with NucBlue stain (R37605, Invitrogen) for 15 minutes, then imaged using Zeiss LSM 880 Inverted Laser Scanning Confocal Microscope following manufacturer instructions under 37°C and 5% CO_2_ incubation with 63x magnification. Confocal microcopy images were analyzed using Fiji (NIH) and 3-D renderings of z-stack images were analyzed with Imaris (Oxford Instruments) using the cell biologist software package.

### Protein immunoprecipitation

Protein immunoprecipitation. Cells were lysed with RIPA (50 mM Tris [pH 8.0], 150 mM NaCl, 0.1% SDS, 0.5% sodium deoxycholate, and 1% IGEPAL supplemented with super saturated PMSF (1:1000) and protease inhibitor cocktail (1:100) (P8340, Sigma-Aldrich). anti-FLAG agarose magnetic beads (Invitrogen) were washed 3x with RIPA and then incubated with RIPA+ 5% BSA at 4°C for 1 hour with head-over-tail rotation prior to adding lysate. Quantified protein (1mg) was incubated with anti-FLAG beads in RIPA buffer supplemented with super saturated PMSF (1:1000) and protease inhibitor mixture (1:100) + 0.2% BSA at 4°C for 1 hour with head-over-tail rotation. Beads were washed 3x with 1mL of RIPA and eluted with 2X Laemmli buffer at 100°C for 8 minutes. Proteins were resolved by SDS/PAGE and immunoblotting, as above.

For on bead ubiquitination reactions quantified protein (1mg) was incubated with anti-FLAG beads in RIPA buffer + 0.2% BSA at 4°C for 1 hour with head-over-tail rotation. Beads were washed 3x with 1mL of 1xPBS. Reaction mixtures of 1µM CHIP, 100nM E1, 1µM UBE2D3, 5mM ATP, 5mM MgCl_2_, and 500µM ubiquitin were prepared in a kinase buffer (50mM Tris, 50mM KCl, 0.2mM DTT, pH 7.5), added to the beads, reactions were incubated at 37°C for the indicated times then stopped with the addition of 2x Laemmli buffer at 100°C for 8 minutes. Proteins were resolved by SDS/PAGE and immunoblotting, as above

For USP21 proteolysis quantified protein (1mg) was incubated with anti-FLAG beads in RIPA buffer + 0.2% BSA at 4°C for 1 hour with head-over-tail rotation. Beads were washed 3x with 1mL of 1xPBS. USP21 in 1xPBS was incubated with beads at indicated concentrations at room temperature for 1 hour. For USP21 inhibition, USP21 was incubated with 20mM Iodoacetamide, 20mM N-Ethylmaleimide, protease inhibitor cocktail (1:100) in PBS for 30 minutes at RT prior to incubation with beads. Reactions were stopped with the addition of 2x Laemmli buffer at 100°C for 8 minutes. Proteins were resolved by SDS/PAGE and immunoblotting, as above. USP21 was produced in house

### Bio-ID

Expression plasmids for miniTurbo was obtained from Addgene (plasmid #107170) and modified to remove the nuclear export signal (70). CHIP was cloned into the vector using the HindIII and NheI restriction sites. The A52G mutation was added by site-directed mutagenesis (Agilent, QuikChange Lightning). MiniTurbo tagged CHIP (CHIP^MT^), mutant CHIP (CHIP^MT,A52G^) or miniTurbo vector were transfected into HEK293T cells at 60% confluency in 10 cm dishes according to manufacturer’s directions (Lipofectamine 3000, Invitrogen). 24 hours after transfection the media was changed and 16 hours later 500µM of biotin was added. The cells were incubated for 30 minutes prior to termination of the reaction by placing the cells on ice and washing 5 times with ice-cold PBS. Cells were then harvested in PBS and spun down at 1500 RPM for 3 minutes at 4°C. The cell pellets were resuspended in 500µL of RIPA buffer (50mM Tris, 150mM NaCl, 0.1% SDS, 0.5% sodium deoxycholate, 1% IGEPAL, pH 8.0) with PMSF and protease inhibitor cocktail. The cells were then allowed to lyse on ice for 5 minutes prior to sonication and centrifugation at 4°C for 10 minutes at 10,000rpm. The supernatant was removed and saved and a BCA assay (Pierce) was performed to determine total protein content.

In a 1.7mL tube, 30µL of Neutravidin beads (Thermo Fisher) was washed 3 times with 500µL of RIPA buffer. Lysate was added to the beads (total of 1.6mg of protein) and allowed to tumble overnight at 4°C. The next morning, the beads were spun at 600g at 4°C and the lysate removed. The beads were transferred to low-binding Epitubes (Eppendorf) and a series of room temperature washes were done with a 21 gauge needle and 1mL syringe to remove any unbound or nonspecific proteins. 500µL of each wash solution was applied and allowed to rock for 10 minutes before removal and application of the next wash. The washes consisted of two washes with 2% SDS, one wash with 1% TritonX100, 1% sodium deoxycholate, 25mM lithium chloride, two wash with 1M sodium chloride, and five washes with 50mM ammonium bicarbonate. After the final wash, bound proteins were eluted from the bead by adding 70µL elution buffer (125mM Tris pH 6.8, 4% SDS, 10mM DTT, 5mM biotin), boiling at 95 °C for 5 minutes and vortexing 3X during this time. The beads were then spun briefly at 600g and the supernatant transferred to a new low-binding Epitube and stored at -80°C until delivery to the proteomics core. The experiment was repeated in triplicate.

### NMR spectroscopy

Uniformly ¹⁵N-labelled CHIP TPR domain (residues 21-154) was expressed in *E. coli* BL21(DE3) grown in M9 minimal medium containing ¹⁵N-ammonium chloride as the sole nitrogen source and purified as described above. Samples contained 200 µM ¹⁵N-TPR in (20 mM HEPES pH 7.5, 50 mM NaCl, 1mM EDTA, 5mM β-mercaptoethanol, 10% glycerol, 1 mM DTT), with 10% (v/v) D₂O. For titrations, unlabeled -ALGVD, -ALGVA, or CHMP2B charged-region peptides were added at the indicated molar ratios with the carboxylate-clamp control utilizing ¹⁵N-labelled CHIP^K30A^ TPR. ¹H–¹⁵N HSQC spectra were acquired at 25°C on a 600 MHz Bruker Avance III spectrometer equipped with a cryogenic probe, processed in NMRPipe, and analyzed in Poky. Chemical shift perturbations were calculated as Δδ = √(Δδ_H² + (Δδ_N × 0.154)²); residues with Δδ above the threshold indicated in each panel were considered significantly perturbed, and resonances that disappeared upon peptide addition were recorded separately.

### Mass photometry

Measurements were performed on a Refeyn One mass photometer at room temperature. Instrument was calibrated with NativeMark™ Unstained Protein Standard (Thermo). Before measurement, CHIP, ^mCherry^CHMP2B^LWWPD^, or CHIP^K30A^ (alone or mixed at the indicated ratios) were diluted with 50 mM Tris pH 7.5, 150 mM NaCl, 1 mM TCEP to a final concentration of 100 or 200 nM. After focusing on 10 µL buffer, 10 µL of sample was added and mixed rapidly. movies were recorded for 50 s. Mass distributions were obtained by contrast-to-mass calibration and fitted to Gaussian functions in DiscoverMP.

### Size-exclusion chromatography–multi-angle light scattering (SEC-MALS)

Recombinant CHIP (100 µM, 250 µL) was injected onto a ENrich™ SEC 650 10 x 300 Column (BIO-RAD equilibrated in 50 mM Tris pH 7.5, 150 mM NaCl, 1 mM TCEP at 0.5 mL/min on NGC chromatography system (BIO-RAD) coupled in-line to a Wyatt Dawn HELEOS-II MALS detector (Wyatt) and a Optilab T-rEX refractive-index detector (Wyatt). Data were analyzed in ASTRA 6.1 using a protein dn/dc of 0.185 mL/g, and molar masses were fitted across the elution peaks. BSA measurement was used for normalization of MALS detector signals.

## Statistical analysis

Analyses were performed in GraphPad Prism 11. Unless otherwise stated, data are shown as the standard deviation of three independent biological replicates, with n given in each figure legend. FP binding and competition data were fitted to one-site binding models, and K_d_ values are stated. All replicates were biological replicates and unblinded.

### LC-MS/MS Sample Preparation and Data Collection

For miniTurbo ID, samples were spiked with undigested bovine casein at a total of either 1 or 2 pmol as an internal quality control standard. Next, samples were reduced with 10mM dithiolthreitol for 30 minutes at 80°C, alkylated with 20mM iodoacetamide for 30 minutes at room temperature, then supplemented with a final concentration of 1.2% phosphoric acid and 623 μL of S-Trap (Protifi) binding buffer (90% MeOH/100mM TEAB). Proteins were trapped on the S-Trap microcartridge, digested using 20ng/μL sequencing grade trypsin (Promega, sequencing grade) for 1 hour at 47°C, and eluted using 50mM TEAB, followed by 0.2% FA, and lastly using 50% ACN/0.2% formic acid. All samples were then lyophilized to dryness. Samples were resolubilized using 12μL of 1% TFA/2% ACN with 25fmol/μL yeast ADH.

Quantitative LC/MS/MS was performed on 4μL using a nanoAcquity UPLC system (Waters Corp) coupled to a Thermo Orbitrap Fusion Lumos high resolution accurate mass tandem mass spectrometer (Thermo) equipped with a FAIMSPro device via a nanoelectrospray ionization source. Briefly, the sample was first trapped on a Symmetry C18 20mm × 180μm trapping column (5μL/minute at 99.9/0.1 v/v water/acetonitrile), after which the analytical separation was performed using a 1.8 μm Acquity HSS T3 C18 75 μm × 250 mm column (Waters Corp.) with a 90-minute linear gradient of 5 to 30% acetonitrile with 0.1% formic acid at a flow rate of 400 nL/minute with a column temperature of 55°C. Data collection on the Fusion Lumos mass spectrometer was performed for three difference compensation voltages (-40v,-60v,-80v). Within each CV, a data-dependent acquisition (DDA) mode of acquisition with a r=120,000 (@ m/z 200) full MS scan from m/z 375 – 1500 with a target AGC value of 4×10^5^ ions was performed. MS/MS scans were acquired in the ion trap in Rapid mode with a target AGC value of 10^4^ and max fill time of 35 millisecond. The total cycle time for each CV was 0.66 second, with total cycle times of 2 seconds between like full MS scans. A 20-second dynamic exclusion was employed to increase depth of coverage. The total analysis cycle time for each injection was approximately 2 hours.

### LC-MS/MS Data Analysis

For miniTurbo ID, following UPLC-MS/MS analyses, data were imported into Proteome Discoverer 2.5 (Thermo Scientific Inc.) and individual LCMS data files were aligned based on the accurate mass and retention time of detected precursor ions (“features”) using Minora Feature Detector algorithm in Proteome Discoverer. Relative peptide abundance was measured based on peak intensities of selected ion chromatograms of the aligned features across all runs. The MS/MS data was searched against the SwissProt H. sapiens database (downloaded in Nov 2019), a common contaminant/spiked protein database (bovine albumin, bovine casein, yeast ADH, etc.), and an equal number of reversed-sequence “decoys” for false discovery rate determination. Sequest with Infernys enabled (v 2.5, Thermo PD) were utilized to produce fragment ion spectra and to perform the database searches. Database search parameters included fixed modification on Cys (carbamidomethyl) and a variable modification on Met (oxidation). Precursor mass tolerances were 2.0ppm and product ion mass tolerances were 0.8Da with full trypsin enzyme rules required. Peptide Validator and Protein FDR Validator nodes in Proteome Discoverer were used to annotate the data at a maximum 1% protein false discovery rate based on q-value calculations. Peptide homology was addressed using razor rules in which a peptide matched to multiple different proteins was exclusively assigned to the protein has more identified peptides. Protein homology was addressed by grouping proteins that had the same set of peptides to account for their identification. A master protein within a group was assigned based on % coverage.

Prior to imputation, a filter was applied such that a peptide was removed if it was not measured in at least 2 unique samples (50% of a single group). After that filter, any missing data missing values were imputed using the following rules: 1) if only a single signal was missing within the group of three, an average of the other two values was used or 2) if two out of three signals were missing within the group of three, a randomized intensity within the bottom 2% of the detectable signals was used. A normalization was then applied to the data by excluding the highest and lowest 10% of the signals and then making the average of the remaining signals be the same across all samples. To summarize to the protein level, all peptides belonging to the same protein were summed into a single intensity. These normalized protein level intensities were what was used for the remainder of the analysis.

### Whole-cell and ubiquitin-remnant (di-Gly) proteomics

Whole-cell and ubiquitin-remnant (K-ε-GG) proteomic analyses were performed by the Duke Proteomics and Metabolomics Core Facility. For each experiment, 18 samples were analyzed, comprising three biological replicates each of MEFs expressing mCherry (CHIP-knockout control), Myc/His-tagged wild-type CHIP, or Myc/His-tagged CHIP-A52G, collected under basal (37 °C) and heat-shock conditions; the comparisons reported here used the 37 °C samples. For whole-cell proteomics, 50 µg of protein per sample was reduced (10 mM DTT, 45 min, 32 °C), alkylated (20 mM iodoacetamide, 30 min, RT), and digested overnight at 37 °C with sequencing-grade trypsin (Promega, 1:50), then desalted (Waters Sep-Pak) and resolubilized with yeast ADH as a standard. For di-Gly proteomics, 1.5 mg of protein per sample was reduced, alkylated, and digested with trypsin (1:50) overnight at 32 °C, after which K-ε-GG peptides were enriched using the PTMScan HS Ubiquitin/SUMO Remnant Motif (K-ε-GG) Kit (Cell Signaling Technology). Peptides were analyzed on a Waters M-Class UPLC coupled to a Thermo Orbitrap Fusion Lumos (Acquity HSS T3 C18, 90-min gradient, 400 nL/min), data-dependent, with a 120,000-resolution full scan and ion-trap MS/MS; the whole-cell analysis additionally used a FAIMSPro device (−40/−60/−80 V). Data were processed in Proteome Discoverer 3.0 with Sequest against SwissProt *Mus musculus* (1% FDR; carbamidomethyl-Cys fixed, Met oxidation variable, and the Lys −GG remnant variable for di-Gly), total-intensity and trimmed-mean normalized with imputation, and (for whole-cell) summed to protein level. The di-Gly experiment identified 17,748 K-ε-GG sites on 3,731 proteins.

### Proteomic data analysis

Normalized intensities were used for all comparisons; fold changes between CHIP-expressing and CHIP-knockout (mCherry) MEFs at 37 °C were the ratio of mean replicate intensities, with significance by two-tailed Welch’s t-test. CHMP4B (Q9D8B3) protein abundance was 16% higher in CHIP-expressing cells; of its two detected ubiquitination sites, K107 was 4.92-fold lower in CHIP-knockout cells (p = 0.016) while K17 was unchanged (p = 0.34). Detected CHMP4B peptides spanned ∼42% of the sequence and 10 of its 26 lysines.

## Expanded View Figure Legends

**EV 1: Validation of the CHIP proximity labeling screen. A.** Levels of CHIP in CHIP^MT^ and CHIP^MT,A52G^ samples were similar in the proximity labeling screen. The normalized peptide intensity from three biological replicates were quantified from samples expressing MT (negative control), CHIP^MT^, or CHIP^MT,A52G^ (n=3; p-value: *** = <0.001). **B-D.** The amount of chaperones detected was increased in ^MT^CHIP compared to the negative control and ^MT^CHIP^A52G^. Same as in A except the HSPA1A (**B**), HSPA8 (**C**), and HSP90AA1 (**D**) normalized peptides were quantified (n=3; p-value: ** = <0.01, *** = <0.001, **** = <0.0001). **E.** No significant interaction was identified between CHIP and proteins that terminate in phenylalanine. Fluorescence polarization assays were performed with 5-mer peptides that represent the C-termini of proteins that end in phenylalanine from our proximity labeling screen. No significant interactions were observed (n=3).

**EV 2: Validation that the ALGVD peptide binds to the TPR domain of CHIP. A.** Levels of CHMP2B are decreased with CHIP^MT,A52G^ compared to CHIP^MT^ in the proximity labeling screen. The normalized peptide intensity from three biological replicates were quantified from samples expressing MT (negative control), ^MT^CHIP, or ^MT^CHIP^A52G^ (n=3; p-value: *** = <0.001). **B**. Optimization of the CHIP/CHMP2B NanoBiT assay. NanoBiT assays were performed with the various combinations of CHMP2B/CHIP respectively to identify the optimal tag position. **C.** Detection of the CHIP/Hsp70 interaction via NanoBiT. The CHIP/Hsp70 interaction was monitored as a positive control for figure 2b (n=4). **D,E.** Validation of binding of the C-termini of TFIIA to the TPR domain of CHIP. Seven-mer peptides of either Hsp70 (positive control) or TFIIAα (with and without mutation of the terminal aspartate to alanine) were used in FP assays with either recombinant CHIP or CHIP^K30A^ (n=3). **F,G.** The C-termini of PSMB1 and DHX30 do not interact with CHIP. Fivemer peptides of PSMB1 and DHX30 (with and without mutation of the terminal aspartate to alanine) were used in FP assays with either recombinant CHIP or CHIP^K30A^. **H.** A seven-mer peptide of CHMP2B does not optimally bind CHIP. FP assays with either CHIP or the final seven amino acids of CHMP2B were performed (n=3). **I.** Spectra of ^15^N-labelled CHIP-TPR domain with ALGVD or ALGVA peptide added or of CHIPK30A-TPR domain with ALGVD are shown.

**EV 3: Validation that the DDEEE peptide binds to the TPR domain of CHIP. A.** ^15^N-labelled CHIP TPR domain was purified and analyzed by 2D ^1^H-^15^N HSQC analysis either alone in the presence of a 2:1 ration of -IEEVD peptide to CHIP or a 2:1 ratio of CHMP2B^131–160^ peptide to CHIP. **B.** SEC-MALS detects CHIP present as a dimer (peak 3) or higher order species (peaks 1 and 2) in solution. Recombinant CHIP was purified and analyzed by SEC-MALS.

**EV 4: Deletion of CHIP does not change levels of CHMP2B. A.** Wildtype (+/+) or CHIP knockout (-/-) mouse embryonic fibroblasts were collected and analyzed by SDS-PAGE and subsequent western blotting with the indicated antibodies. No change in levels of CHMP2B was detected. **B.** Quantification of A (n=3).

**EV 5: SCA48 and FTD mutations in CHIP and CHMP2B prevent ubiquitination of CHMP2B by CHIP. A.** SCA48 mutations prevent ubiquitination of CHMP2B. In vitro ubiquitination assays were performed with the proteins indicated for 1 hour at 37°C prior to analysis by SDS PAGE and subsequent western blotting (n=3). **B**. Mutations in CHMP2B that cause FTD prevent ubiquitination of CHMP2B by CHIP. Same as in **A** but with mutant versions of CHMP2B as indicated (n=3). * indicate nonspecific bands co-purified with CHMP2B variants.

