## Supplemental Data for "A CHIP·CHMP2B E3 ligase complex ubiquitinates CHMP4B and regulates endo-lysosomal morphology"

### Supplemental Figure 1

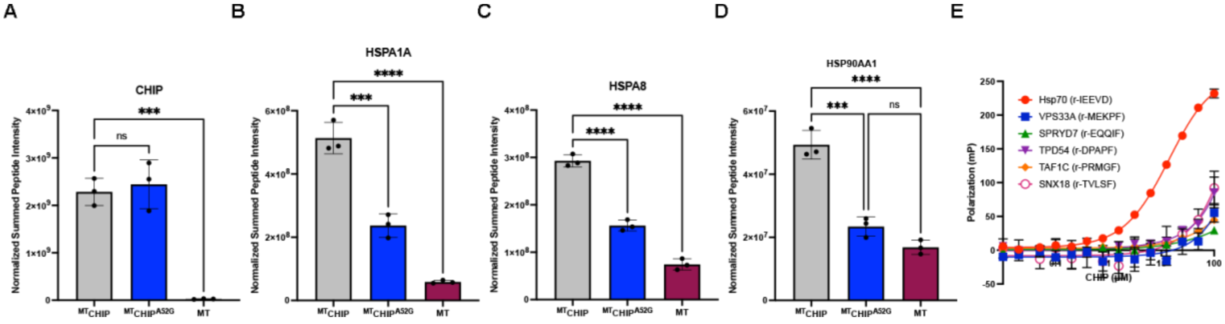

### Supplemental Figure 2

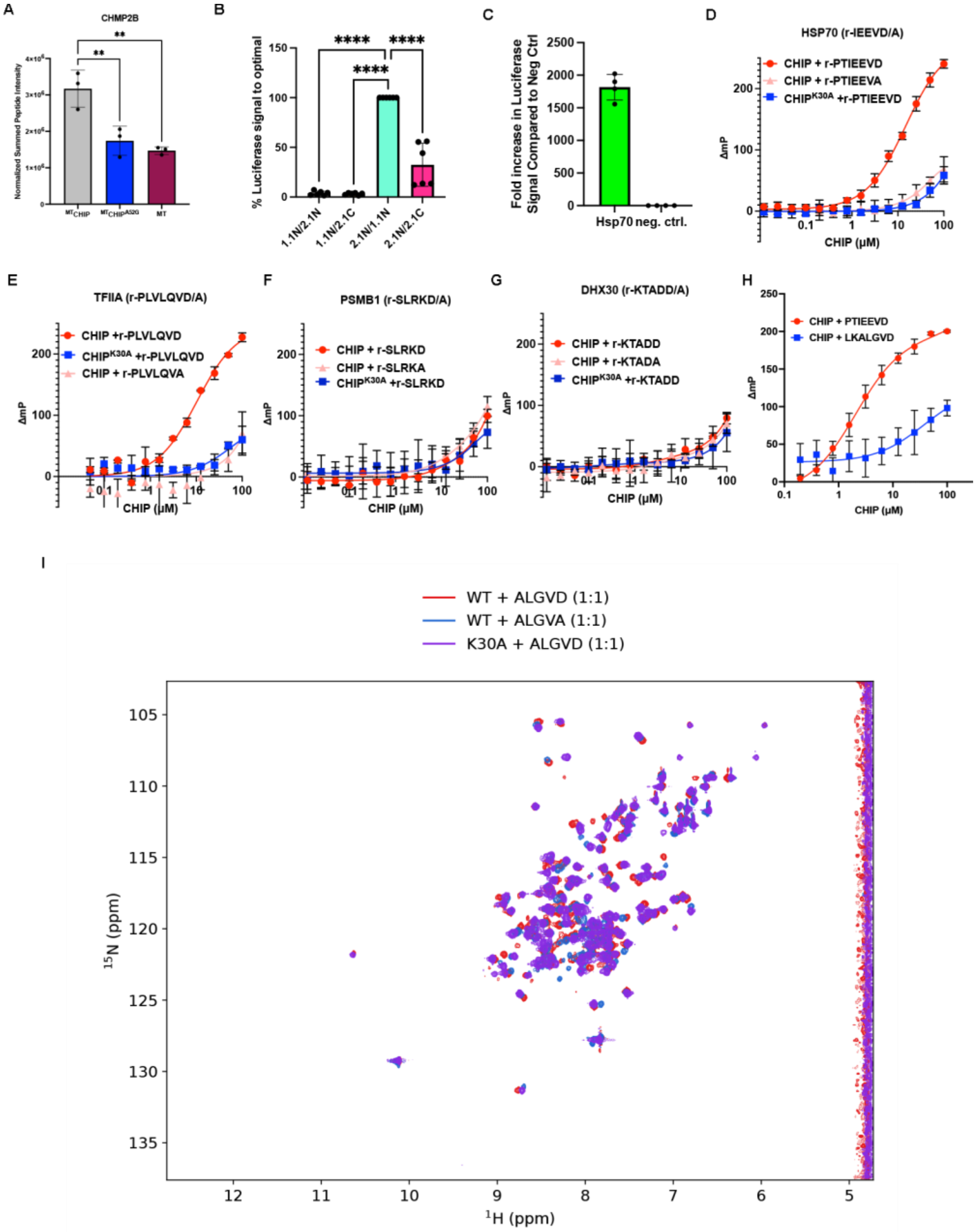

### Supplemental Figure 3

**A**

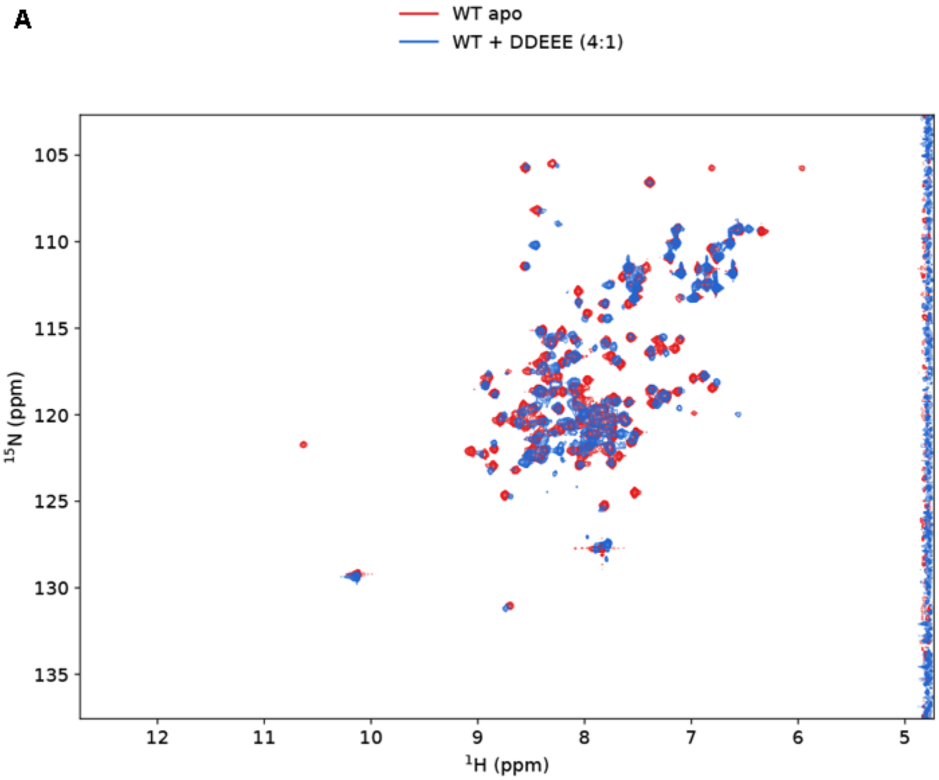


**B**

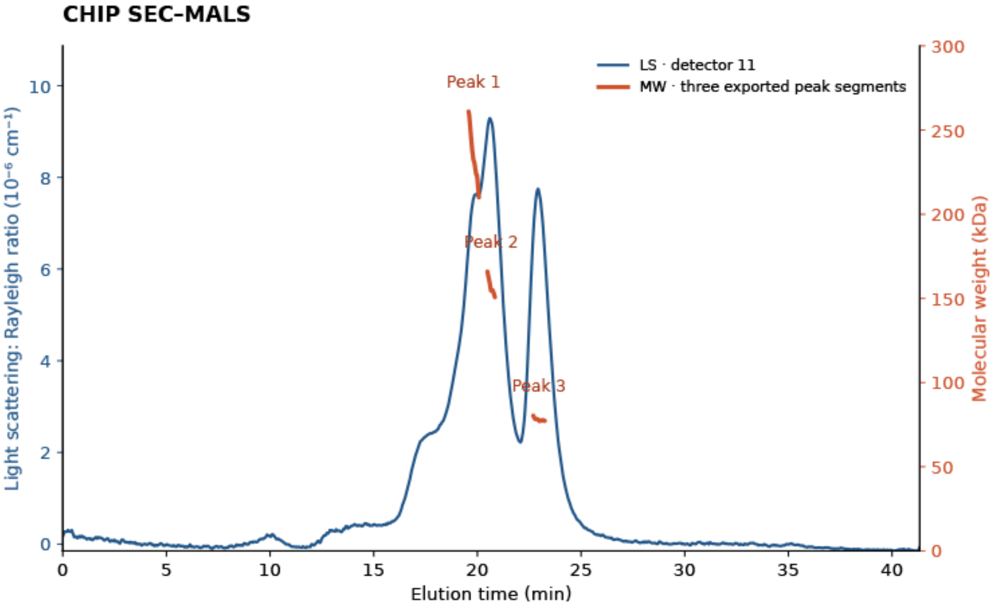

Supplemental Figure 4

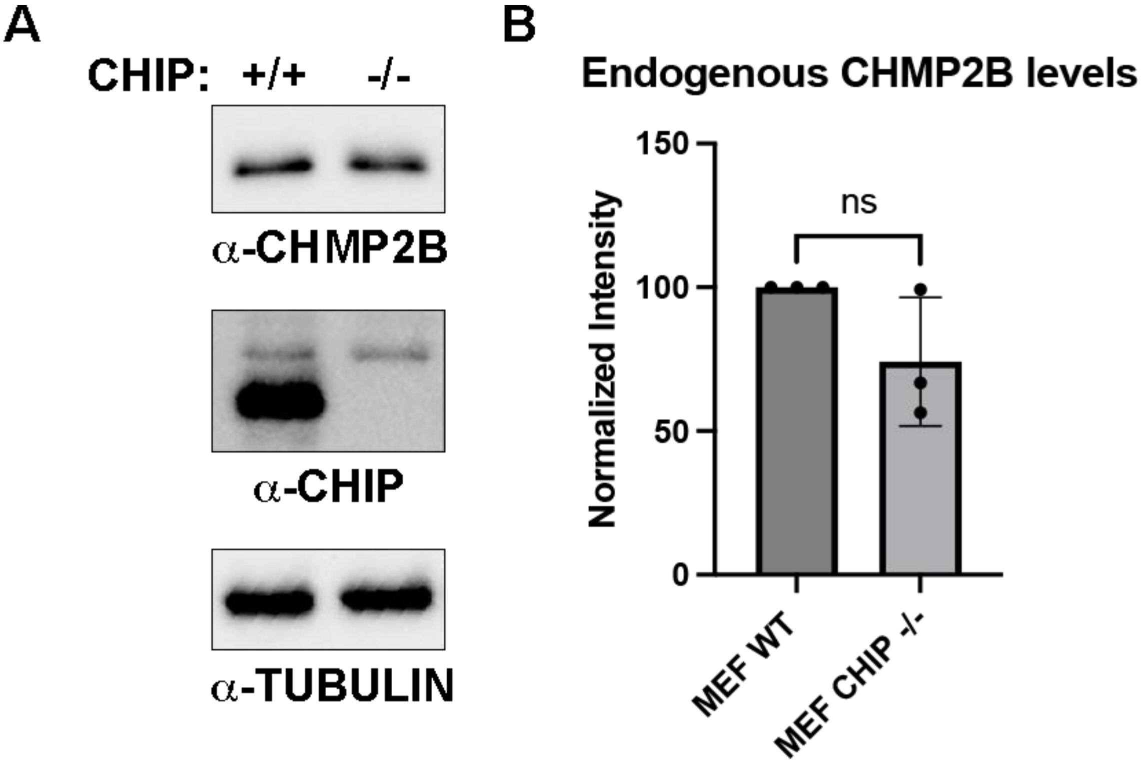

### Supplemental Figure 5

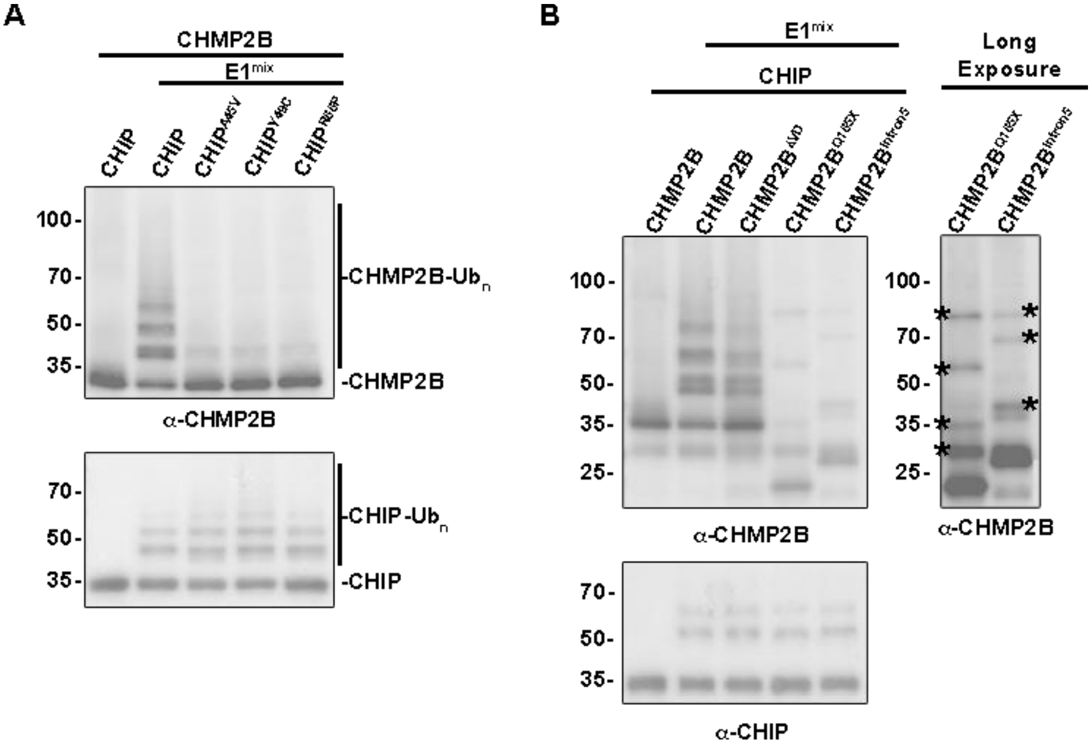



### Supplemental Figure Legends

**Supplemental Figure 1: Validation of the CHIP proximity labeling screen. A.** Levels of CHIP in $CHIP^{MT}$ and $CHIP^{MT,A52G}$ samples were similar in the proximity labeling screen. The normalized peptide intensity from three biological replicates were quantified from samples expressing MT (negative control), $CHIP^{MT}$, or $CHIP^{MT,A52G}$ (n=3; p-value: *** = <0.001). **B-D.** The amount of chaperones detected was increased in $^{MT}CHIP$ compared to the negative control and $^{MT}CHIP^{A52G}$. Same as in A except the HSPA1A (**B**), HSPA8 (**C**), and HSP90AA1 (**D**) normalized peptides were quantified (n=3; p-value: ** = <0.01, *** = <0.001, **** = <0.0001). **E.** No significant interaction was identified between CHIP and proteins that terminate in phenylalanine. Fluorescence polarization assays were performed with 5-mer peptides that represent the C-termini of proteins that end in phenylalanine from our proximity labeling screen. No significant interactions were observed (n=3).
